# Peptide sharing limits protein attribution across human proteomics

**DOI:** 10.64898/2026.12.20.775502

**Authors:** Laura Capasso, William A. Donald

## Abstract

Biochemical processes governing cellular function and disease are revealed by tracking changes in protein abundance across the proteome.^1–3^ Mass spectrometry-based proteomics measures these changes, but peptides shared by multiple proteins can leave their molecular source unresolved.^4^ Here we show that peptide sharing is pervasive across human proteomics studies and can alter inferred protein abundances and the protein sources implicated in disease. Across 1,535,232 peptide sequences from 32 human studies, sharing involved 91.0% of matched reference proteins and 56.9% of represented genes. Peptide regions shared by proteins from different genes were more evolutionarily conserved than gene-unique regions within 87.2% of analysable proteins. Stricter filters added no evidence to distinguish protein sources, and additional proteases recovered little additional source-identifying evidence. Although peptide ratios were generally accurate in defined proteome mixtures, inferred source abundances depended strongly on how shared signals were allocated. Reassessment of peptide evidence in Alzheimer’s and Parkinson’s cerebrospinal-fluid studies found that 33.9% of conventionally reported associations lost statistical support or combined opposing peptide changes. To address these limits, we developed an attribution-aware statistical framework that reports each result at the protein, gene or gene-group level supported by its peptides. The Human Protein Attribution Atlas maps measured peptides to compatible proteins and genes. The Attribution Workbench tests for abundance changes using unique and shared peptide evidence. These findings strengthen the case for proteome-wide measurements that distinguish competing protein sources, enabling more precise tests of the molecular mechanisms underlying biological change.

## Introduction

Understanding which proteins underpin biological processes is central to explaining cellular function and disease.^5^ Mass spectrometry-based proteomics tracks changes in protein abundance across thousands of proteins in cultured cells, tissue samples and clinical cohorts, supporting mechanistic studies, biomarker discovery and therapeutic development.^3,6^ The biological meaning of these changes depends on which proteins contribute, because closely related proteins, including isoforms produced by the same gene, can have distinct functions.^5,7^

Bottom-up proteomics identifies and quantifies peptides released by proteolytic digestion and matches their sequences to reference proteins to infer protein identities and abundances.^8^ Isoforms and homologous proteins encoded by different, related genes can share identical sequence regions, allowing the same peptide to match several possible sources. In samples containing several species, shared peptide sequences can also leave the organism of origin unresolved. Detected peptides usually cover only part of a protein, so sequences that distinguish among compatible protein sources may remain unobserved.^7^ The peptides supporting an abundance change may therefore identify one protein, identify a gene without resolving its protein form, or remain compatible with proteins encoded by several genes. For example, measuring peptides specific to some isoforms of the microtubule-associated protein tau, encoded by the *MAPT* gene, can help distinguish neurodegenerative diseases.^9^

Existing methods interpret shared peptides by finding the smallest set of proteins that explains the detected peptides, estimating the probability that each protein is present, or combining peptide evidence at the gene level.^4,8,10–19^ Quantification methods estimate protein abundances by modelling shared peptide signals or dividing them among possible protein sources.^20–22^ Analyses that retain peptide-level differences can also reveal abundance changes obscured when proteins are reported in groups.^23,24^ How often peptide sharing limits the interpretation of proteome-wide experiments remains unclear. We therefore examined how extensively it affects abundance estimates across the human proteome and which disease-associated changes can be attributed to individual proteins.

Here we examine 1,535,232 peptide sequences from 87 analysed datasets across 32 human studies to assess how extensively peptide sharing affects the identification of protein sources. Mapping observed peptides to compatible reference proteins and their encoding genes reveals pervasive sharing. Across the human cell cultures, tissues and body fluids analysed, gene-shared peptides yield 1.12 to 2.23-fold stronger signals than gene-unique peptides (group medians), consistent with contributions from several proteins. Reanalysis of defined proteome mixtures shows that peptide ratios are generally accurate, but inferred protein abundances depend strongly on how shared signals are divided. To examine the consequences for disease interpretation, we reassess Alzheimer’s and Parkinson’s cerebrospinal-fluid studies and find that around one-third of conventionally selected disease associations (nominal *P* ≤ 0.05) lose statistical support or combine opposing peptide changes. Our attribution-aware statistical framework tests abundance differences and reports each result at the protein, gene or gene-group level supported by its peptides. We developed the Human Protein Attribution Atlas to inspect peptide-to-protein mappings and the Attribution Workbench to test for abundance changes using unique and shared peptide evidence. These resources guide follow-up of proteome-wide associations by helping researchers select measurements that distinguish competing protein sources and design experiments that test their biological roles.

### Protein origin is widely ambiguous

To assess the extent of peptide sharing across human proteomics studies, we assembled a collection of identified peptide sequences from 32 studies spanning 19 human sample types (Fig. 1a,b). The collection comprised 87 analysed datasets, each containing peptide sequences evaluated together from one or more LC-MS/MS runs or samples. Mapping the observed peptide sequences to reference proteins and their encoding genes identified sharing at both levels. Of 1,535,232 mapped peptide sequences, 919,487 (59.9%) matched multiple reference proteins and were classified as protein-shared. These comprised 846,352 gene-unique sequences, 72,346 gene-shared sequences and 789 gene-unresolved sequences, representing 55.1%, 4.7% and 0.05% of all mapped peptide sequences, respectively. Protein-shared peptides could map to proteins encoded by one gene or several (Fig. 1c).

**Fig. 1.**
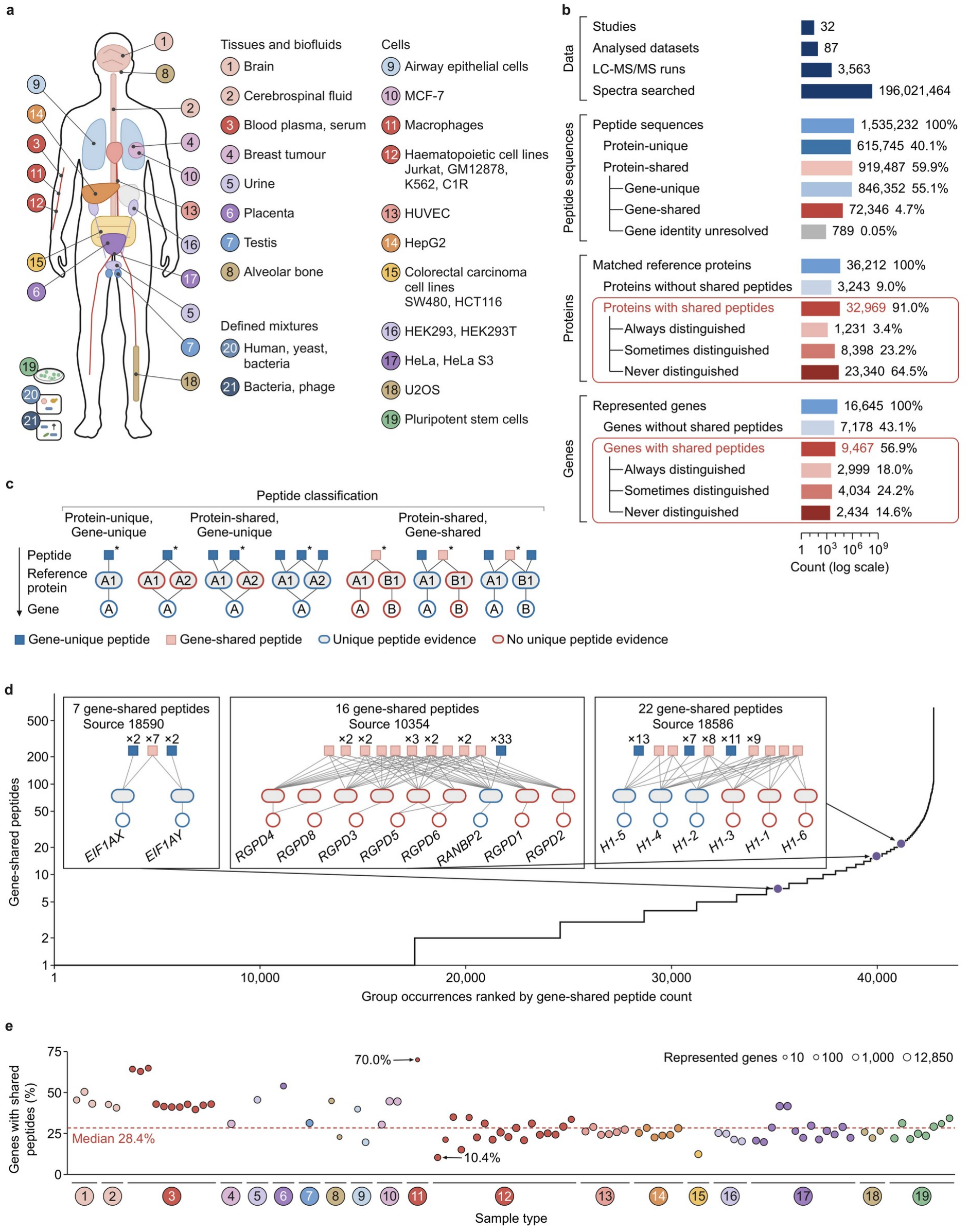
| Peptide sharing limits protein and gene attribution across human proteomics. **a,** Sample types; defined mixtures (20, 21) are excluded from the human analyses in b–e. **b,** Dataset totals and sharing classes for peptide sequences, matched reference proteins and represented genes. Runs and spectra cover 70 PeptideAtlas searches. The gene-shared count shown is for the protein-shared branch. Always/Sometimes/Never denote unique evidence in all/some/no datasets with sharing for that protein or gene. Bars are logarithmic. **c,** Peptide classification. Shapes denote peptides, reference proteins and genes. Blue and pink squares mark gene-unique and gene-shared peptides. Asterisks mark classified peptides. Blue and red outlines indicate whether unique evidence was observed at that level. **d,** Gene-group occurrences ranked by gene-shared peptide count; recurring groups count separately per analysed dataset. Insets are selected complete networks, with ranks marked. Source labels identify the original database searches. ×N aggregates sequences with identical complete protein mappings. **e,** Each point shows the percentage of represented genes with shared peptides in one of 87 analysed datasets derived from 85 database searches. Sample-type numbers and colours follow **a**. Point area scales with the logarithm of represented-gene count. Dashed line, median 28.4%.

We classified a protein or gene as always, sometimes or never distinguished when at least one peptide unique to that source was observed in all, some or none of the datasets in which it had shared peptides (Fig. 1b). At the protein level, 32,969 of 36,212 matched reference proteins (91.0%) had shared peptides. For 23,340 matched reference proteins (64.5% of the total), mostly annotated isoforms, no protein-unique peptide was observed in any dataset in which they had shared peptides. At the gene level, 9,467 of 16,645 represented genes (56.9%) had shared peptides in at least one dataset. Among these genes, 2,999 were always distinguished, 4,034 sometimes and 2,434 never, representing 18.0%, 24.2% and 14.6% of all represented genes, respectively.

To examine how gene-unique evidence was distributed within groups, we grouped genes linked directly or indirectly by gene-shared peptides in each dataset (Fig. 1d). Each gene group was counted as a separate occurrence in each analysed dataset in which it appeared. Across the 87 analysed datasets, this yielded 42,868 group occurrences (Extended Data Fig. 1a). Every member gene was distinguished by gene-unique peptides in 16,661 occurrences (38.9%), some in 22,035 (51.4%) and none in 4,172 (9.7%). For example, gene-unique peptides distinguished the pyruvate kinase genes *PKM* and *PKLR* without resolving their five reference protein isoforms (Extended Data Fig. 1d). The shared-peptide count alone did not determine whether member genes were distinguished. Many group occurrences contained a single gene-shared peptide, while the examples with more shared peptides showed different distributions of gene-unique evidence (Fig. 1d). The X- and Y-linked translation-initiation factor genes, *EIF1AX* and *EIF1AY*, shared seven of their 11 observed peptide sequences, yet both had gene-unique evidence. In contrast, 16 gene-shared peptides linked the nuclear-pore-protein gene *RANBP2* to seven related *RGPD* (RANBP2-like and GRIP domain-containing) genes, derived from segmental duplications and other rearrangements involving *RANBP2* during primate evolution.^25^ Although 33 gene-unique peptides distinguished *RANBP2*, none distinguished an individual *RGPD* gene. A third group showed an intermediate outcome, in which 22 gene-shared peptides connected six genes encoding histone H1 variants, but only three had gene-unique evidence. A Lys-N dataset from the same cell line distinguished five of these six genes (Extended Data Fig. 2a). Gene-unique evidence therefore distinguished individual members without necessarily resolving the whole gene group.

Additional examples illustrated distinct limits of source attribution. All 25 observed peptides from the calcium-binding protein calmodulin matched the identical reference protein sequences encoded at three distinct loci, *CALM1*, *CALM2* and *CALM3* (Extended Data Fig. 2b). Actins also shared peptides with actin-derived C-terminal regions of POTE-family fusion proteins.^26^ Of 135 peptides in this network, 113 were gene-shared, and only *ACTB*, *ACTG1* and *ACTBL2* had gene-unique evidence (Extended Data Fig. 2c). The proportion of represented genes with gene-shared peptides ranged from 10.4 to 70.0% across datasets (median 28.4%; Fig. 1e). Estimates of sharing varied with the reference and the studies included (Extended Data Fig. 3b,c).

### Common remedies rarely restore origin

We tested whether stricter thresholds for peptide count and length resolved gene-level ambiguity across the 87 analysed datasets (Fig. 2a). We counted represented genes separately in each analysed dataset and summed the counts across datasets. Requiring at least two distinct sequences per gene reduced the represented-gene count by 21.3% and the number of reported ambiguous groups by 47.1%. A minimum peptide length of 20 residues reduced these counts by 35.4% and 72.5%, respectively. As a stringent control, excluding all gene-shared sequences (4.8% of mapped sequences) reduced 44.2% of group occurrences to fewer than two supported genes (Supplementary Data, Checks). None of the 34 thresholds tested added gene-unique peptide evidence. Apparent resolution therefore reflected loss of supported genes without improved source identification (Fig. 2a).

**Fig. 2.**
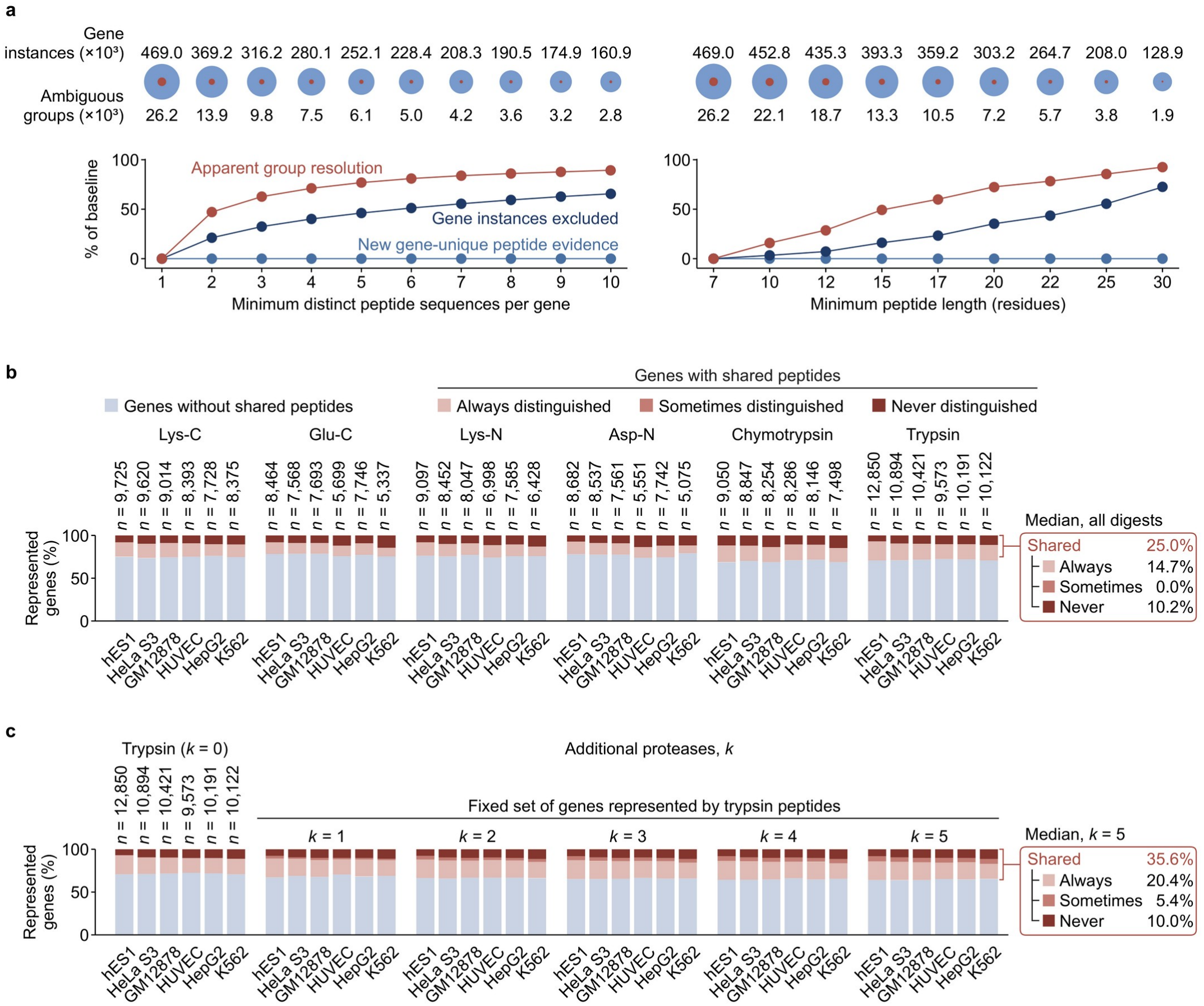
| Common approaches rarely restore protein origin. **a,** Peptide-count (left) and length (right) filters, relative to 469,000 gene instances and 26,207 ambiguous groups in the Fig. 1 collection. Bubbles show retained counts in thousands: blue, gene instances; red, ambiguous groups. Curves give percentages of baseline: excluded gene instances (navy), apparent group resolution (red; groups that no longer count as ambiguous after members are filtered out) and new gene-unique evidence (light blue; zero because reference-derived classes remain fixed). **b,** Complete single-protease digests of six cell lines (36 digests; PXD024364).^7^ Each bar’s *n* is represented genes. Classes follow Fig. 1: no shared peptides, or shared peptides with unique evidence in all, some or no digests with sharing; sometimes distinguished is zero for one digest. **c,** Classification of the fixed set of trypsin-represented genes after adding k proteases. For each cell line and k, the combination that distinguished the most initially unresolved genes was selected retrospectively. Trypsin alone (k = 0) repeats the trypsin measurement in b. Values at right are medians for each class across 36 digests in b and across six cell lines at k = 5 in c. Each protease–cell-line combination was analysed once. “Never distinguished” means that gene-unique evidence was absent in every digest in which a gene had shared peptides. The criterion of no gene-unique evidence across all six digests is assessed in Extended Data Fig. 4c.

Alternative proteases could expose distinguishing peptides missed by trypsin. Trypsin, widely used in bottom-up proteomics, cleaves after lysine and arginine, whereas proteases with different cleavage specificities can generate complementary sequence coverage. We examined published deep-proteome sequencing data (PXD024364),^7^ in which protein extracts from six human cell lines (hES1, HeLa S3, GM12878, HUVEC, HepG2 and K562) were digested separately with Lys-C, Glu-C, Lys-N, Asp-N, chymotrypsin or trypsin and analysed in separate LC-MS/MS runs. Across the 36 digests, a median 25.0% of represented genes had gene-shared peptides and a median 10.2% lacked gene-unique evidence (Fig. 2b). Because the six digests yielded different numbers of peptides, we subsampled each to the smallest peptide count within its cell line (medians of 200 subsamples) (Extended Data Fig. 4a,b). Protease rankings changed after subsampling, but the gap in gene-unique evidence persisted across all six cleavage patterns. For trypsin and chymotrypsin, median proportions without a gene-unique peptide were 10.0% and 11.9% in the complete digests, compared with 9.0% and 11.3% after subsampling, respectively.

Combining digests recovered gene-unique evidence for few genes left unresolved by trypsin. Within each cell line’s fixed trypsin-represented gene set, we retrospectively selected the combination distinguishing the most initially unresolved genes at each number of added proteases (*k* = 1 to 5). Across these gene sets, all six digests together revealed shared peptides for a median 35.6% of genes, including genes that also had gene-unique evidence (Fig. 2c). Trypsin alone left 897 to 1,126 genes per cell line without gene-unique peptides (Extended Data Fig. 4d). The best single additional digest distinguished only 3.7 to 6.8% of these genes, and median recovery across the six cell lines increased from 4.3% with one added protease to 9.7% with all five (Fig. 2 and Extended Data Fig. 4). After all six digests, 86 to 92% of initially unresolved genes still lacked gene-unique peptides (Extended Data Fig. 4d). At matched peptide depth, we compared each added digest with an equally sized set of peptides drawn from those left out of the first trypsin subsample. In every cell line, the median proportion of initially unresolved genes distinguished by the second trypsin subsample was at least as high as for any added digest (Supplementary Data, Checks). Combining these proteases therefore recovered little of the gene-unique evidence missing after trypsin, despite revealing more shared sequences.

We used theoretical digestion to ask whether the remaining genes could yield distinguishing sequences. Within each fixed trypsin-represented set, 827 to 1,035 genes had no gene-unique peptide observed in any of the six digests. Of these, 85.1 to 88.6% had predicted but not observed gene-unique peptides, assuming complete cleavage by the six proteases, no missed cleavages and peptide lengths of 9 to 40 residues (Extended Data Fig. 4c). None were predicted for the remainder under these rules. Deeper coverage could therefore supply gene-unique evidence for most of these genes.

### Sharing changes quantitative estimates

To assess how much signal shared peptides contribute, we compared gene-shared and gene-unique peptide intensities across 13 source groups from ten studies, spanning human cell cultures, tissues, body fluids and defined protein mixtures (Fig. 3a,b). We also included six acquisitions from a defined mixture study combining human, yeast and bacterial protein digests in known proportions (PXD028735),^27,28^ enabling subsequent assessment of ratio accuracy. Gene-shared peptides showed a shift towards higher intensities, with median signals 2.00-, 1.89- and 2.04-fold those of gene-unique peptides in an MCF-7 culture, a concanavalin A-enriched serum sample and a primary breast tumour respectively. Median intensities were higher for gene-shared peptides in all 13 groups, with differences ranging from 0.16 to 1.67 log_2_ units (1.12 to 3.19-fold; Fig. 3b). Shared-peptide signals can combine contributions from multiple proteins. Their greater abundance makes allocating that signal particularly consequential for the abundance inferred for each protein.

**Fig. 3.**
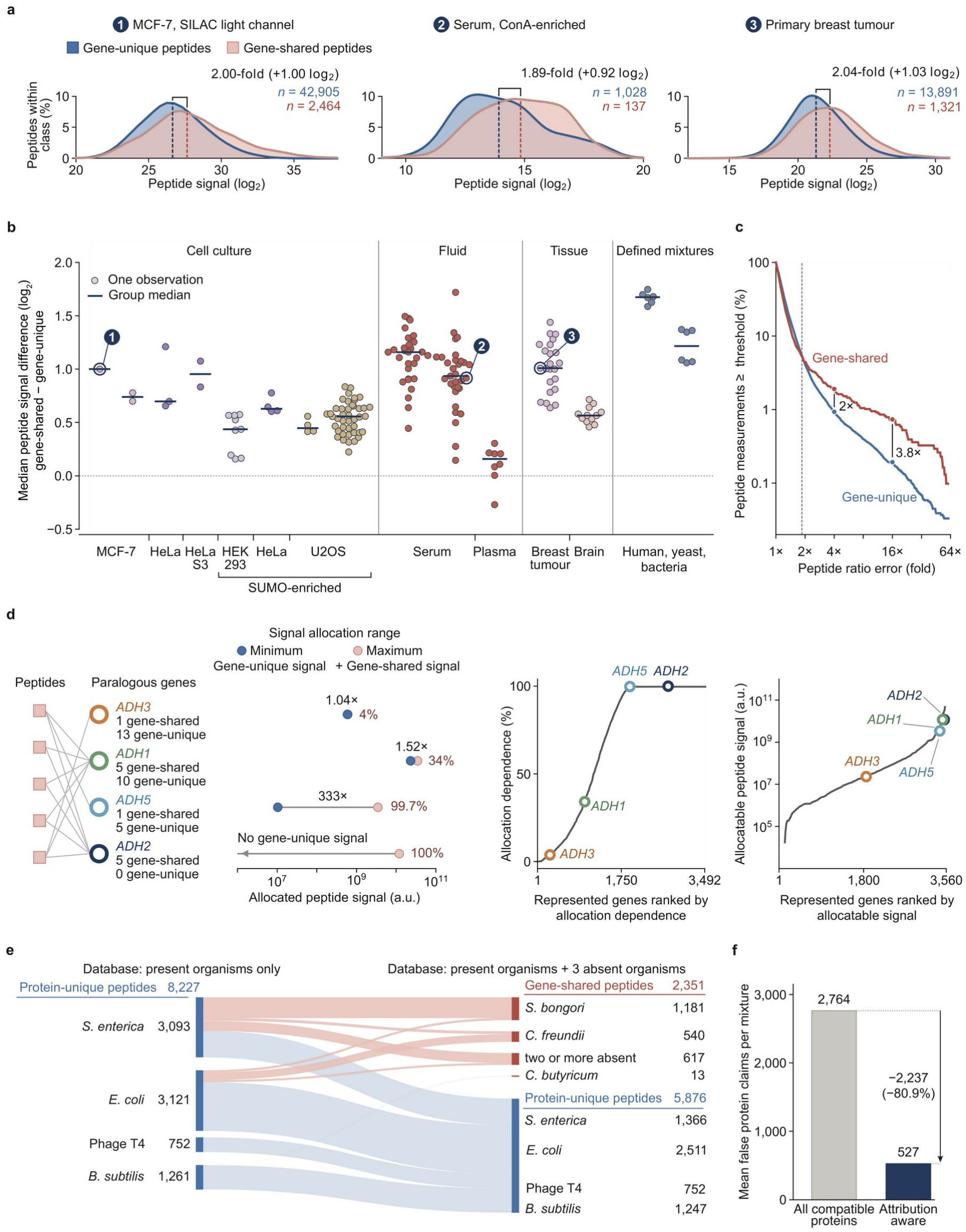
| Shared peptides affect abundance estimates and protein identification. **a,** Distributions of log_2_ peptide signal for gene-unique (blue) and gene-shared (pink) measurements in three representative units. Dashed lines, medians; brackets show the gene-shared–gene-unique median difference in log₂ units and fold change; *n* denotes measurements per class. **b,** Gene-shared minus gene-unique median log₂ peptide signal for 183 units in 13 source groups from ten studies displayed in 15 strips. Points show individual units and lines show group medians. Numbered points correspond to a. Some units come from the same biological sample (Supplementary Data, Studies). **c,** Percentages of gene-unique and gene-shared peptide-charge measurements at or above each fold-error threshold (n = 52,686; PXD028735). Fold error is 2ᵈ, where d is the absolute deviation from the species-specific expected log₂(B/A) ratio. **d,** Condition-A minima contain gene-unique signal only; maxima add compatible shared signal. Allocation dependence is range width/maximum. Ranges are not confidence intervals; maxima cannot all occur together. Ranks: 3,492 condition-A-positive genes (dependence), 3,560 represented genes (allocatable signal). **e,** Distinct peptides pooled across four iPRG-2020 biological replicates (one acquisition each) and remapped by complete compatibility against present-only and augmented databases. **f,** Mean individual absent-organism protein names per mixture under our two reporting rules. The pooled 80.9% counts names withheld; without decoys, absent-organism rates are upper bounds.

The defined mixture allowed us to test whether gene-shared and gene-unique peptides differed in quantitative accuracy by comparing observed and expected ratios (Fig. 3c). Relative to the first mixture, the second contained the same amount of human protein digest, half as much yeast digest and four times as much bacterial digest. Across 52,686 peptide measurements, with each combination of sequence and charge state counted separately, 95.9% of measured ratios were within twofold of their expected values. In the first benchmark, adjusted mean error differences between peptide classes were close to zero in the lowest signal deciles for precursor-form measurements (Extended Data Fig. 5a). To assess whether the comparison depended on the quantification method, we also compared results from five software pipelines applied to the same six LC-MS/MS files from a second known-ratio study combining human, yeast and bacterial protein digests (PXD002952).^29,30^ After accounting for intensity and species, average error differences between gene-shared and gene-unique peptide measurements were modest in both studies (Extended Data Fig. 5b). In the first benchmark, 1.91% of gene-shared and 0.93% of gene-unique peptide measurements had at least fourfold error (Fig. 3c). In the methionine oxidation sensitivity, using strict cutoffs, gene-shared measurements exceeded fourfold error more often under every treatment. The comparison at the strict twofold cutoff depended on the treatment (Extended Data Fig. 5c). In the first benchmark, large ratio errors were more frequent among gene-shared than gene-unique peptides.

Excluding shared peptides or allocating their signal among compatible proteins is routine in protein quantification. We therefore assessed how shared-peptide allocation affected the signal attributed to each gene, using peptide measurements from a mixture containing 65% human, 30% yeast and 5% bacterial protein digests (Fig. 3d). For each gene, we calculated a signal allocation range in which the minimum included only gene-unique peptide signals, whereas the maximum also included the full signal from all compatible gene-shared peptides. Yeast alcohol dehydrogenase genes illustrated this dependence. *ADH3*, supported by 13 gene-unique peptides, had a narrow allocation range, with shared signal accounting for 3.8% of the maximum. By contrast, *ADH5* had five gene-unique peptides but a 333-fold allocation range, with shared signal accounting for 99.7% of the maximum. *ADH2*, with no gene-unique peptides, depended entirely on shared-signal allocation. Thus, even genes distinguished by gene-unique peptides could remain strongly dependent on shared-signal allocation for quantification.

Of the 3,492 represented genes ranked by peptide signal in condition A, 1,528 (43.8%) had 100% allocation dependence, with no measured peptide signal unique to them (Fig. 3d, middle). Their assigned quantity could therefore range from zero to all compatible signal, entirely through allocation choices. Among genes with nonzero shared signal, the amount available for allocation spanned more than five orders of magnitude (Fig. 3d, right). To assess how allocation affected relative abundance estimates, we compared equal division and allocation in proportion to gene-unique signal with quantification using gene-unique peptides alone (Extended Data Fig. 6). Of the 10,173 represented genes compared, 2,042 (20.1%) moved to a different rank decile under at least one allocation rule compared with unique-only quantification. For 825 of those genes the assigned signal changed; the other 1,217 changed decile because other genes’ ranks shifted.

Mixtures of known composition allowed us to test whether shared peptides could lead to individual protein claims for organisms absent from a sample. We analysed four biological replicates of the iPRG-2020 defined-organism mixture (PXD034795), containing *Salmonella enterica, Escherichia coli* infected with bacteriophage T4 and *Bacillus subtilis* (Fig. 3e).^31^ We mapped the same detected peptides to two reference databases, one containing only the present organisms and the other also containing three absent organisms. The expanded reference reduced the number of protein-unique peptides from 8,227 to 5,876, with 2,351 becoming shared across genes from present and absent organisms. Reporting every compatible protein with a positive allocated peptide count yielded a mean of 2,764 false individual protein claims per mixture, corresponding to proteins from absent organisms (Fig. 3f). Requiring protein-unique peptide evidence withheld 80.9% of these false individual protein claims, reducing the mean to 527 per mixture, while retaining shared-peptide evidence at the protein-group level.

To assess agreement with an independent assay before protein-level signal allocation, we compared individual peptide forms, defined by their sequence and modification state, with antibody-based proximity extension measurements of the same targets in 88 participants (Extended Data Fig. 7).^32^ The broader comparison across targets was inconclusive; 90.1% of the 883 analysed targets had no observed gene-shared peptide form. In a within-target analysis of 1,502 peptide forms across 69 targets with both peptide classes and sufficient paired observations, correlations with the corresponding antibody assay were an estimated 0.10 lower for gene-shared than gene-unique forms (95% confidence interval 0.04 to 0.16; adjusted *P* = 0.008; Supplementary Data, Checks).

### Attribution changes disease claims

Proteomic measurements are increasingly used to identify disease-associated proteins in clinical cohorts. We reassessed published associations to ask whether the underlying peptide evidence supported attribution to the reported protein, the reported gene or a group of compatible genes. We first reanalysed proteomic data from three independent cerebrospinal-fluid cohorts in Sweden, Berlin and Magdeburg/Kiel from Bader et al. (197 participants; PXD016278), comparing patients with Alzheimer’s disease and controls within each cohort.^33,34^ Age- and sex-adjusted analyses identified 784 cohort-level claims at nominal *P* ≤ 0.05 (Fig. 4a). In each cohort, we counted each reported protein-group association once for each gene named in the group and retained entries without a gene assignment. We summed each distinct peptide once per sample across the complete set of compatible proteins, repeated the disease-control tests and checked the direction of change for gene-unique peptides.

**Fig. 4.**
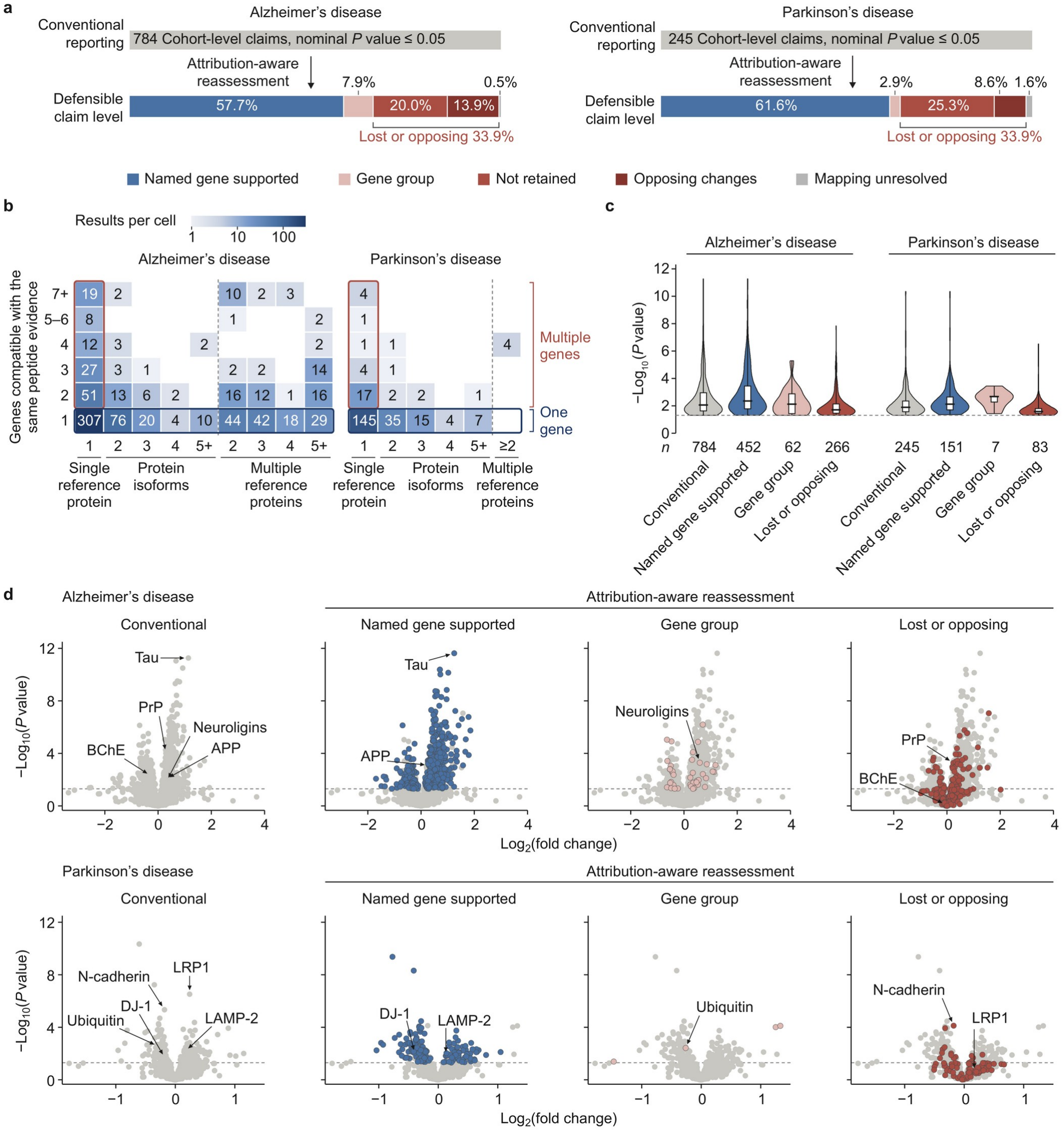
| Peptide attribution changes the specificity of disease-proteomics results. **a**, Reassessment of 784 Alzheimer’s disease (AD) and 245 Parkinson’s disease (PD) cohort-level claims selected at nominal *P* ≤ 0.05, including claims without a reported gene. Named-gene support includes unresolved protein forms. Lost or opposing combines non-retained associations and opposing peptide changes. **b**, Reported protein groups versus genes compatible with the same peptides. Tiles count 782 AD and 244 PD results with at least one recorded compatible identifier. **c**, Nominal *P* values by outcome. Boxes show medians and interquartile ranges, with n below. Four claims per disease with unresolved mapping are included only in the conventional distributions. **d**, Conventional and reassessed log_2_ fold changes (disease versus control) and nominal *P* values. Plots show 4,255 tests from three AD cohorts or 1,395 from two PD cohorts. A further 359 PD tests lacked finite fold-change estimates and are omitted from the plots. Reassessed effects are for complete compatible groups. Colour highlights the indicated outcome. Dashed lines mark *P* = 0.05.

Of the 784 Alzheimer’s disease cohort-level claims identified under conventional reporting, 452 (57.7%) retained support for the named gene, with or without resolution of one protein form, and 62 (7.9%) were supported only at the gene-group level (Fig. 4a, left). Another 266 (33.9%) either lost statistical support when quantities were recalculated for the full compatible group (157, 20.0%) or combined peptide changes in opposing directions (109, 13.9%). Four claims (0.5%) could not be evaluated because a reported or compatible reference entry lacked an established gene assignment. A disease association could therefore remain statistically supported without identifying the reported individual protein.

Reporting a single reference protein did not necessarily imply gene-specific peptide evidence. In 117 (14.9% of 784) Alzheimer’s disease claims, peptides reported under a single reference protein were compatible with at least two genes (Fig. 4b, left). Conventional *P* values overlapped across attribution categories, with low *P* values also observed among claims subsequently classified as lost or opposing (Fig. 4c, left). Strong statistical support could therefore coexist with peptide evidence that identified several possible sources or combined opposing changes.

In the Swedish Alzheimer’s cohort, we asked whether associations passing stricter statistical and fold-change thresholds could be assigned to a single protein (Extended Data Fig. 8a). Of 501 protein groups passing nominal *P* ≤ 0.05, 332 passed a 5% false-discovery rate and 304 passed a 1.2-fold change threshold. Of these 304 groups, only 38 (12.5%) retained support for the named protein, 137 (45.1%) supported one gene without resolving its protein form, and 72 (23.7%) supported a gene group. After we summed the distinct peptides in each compatible group, 43 of 304 groups (14.1%) failed one or both thresholds. Thirty-four failed the 5% false-discovery criterion and nine fell below 1.2-fold. In another 14 groups (4.6%), fewer than 70% of tested component peptides with non-zero effects agreed in direction. Thus, most associations passing stringent statistical and fold-change thresholds still did not identify one protein.

Disease-relevant examples show how these differences arise (Fig. 4d). For tau, the microtubule-associated protein encoded by *MAPT*, estimated abundance was higher in Alzheimer’s disease across all three cohorts (Berlin shown in Fig. 4d), yet the five *MAPT* peptides in Sweden were compatible with 15 reference tau isoforms (Extended Data Fig. 8c). The association for amyloid precursor protein, encoded by *APP*, retained gene-level support from 27 gene-unique peptides. Across the full compatible group, 21 peptides were unique to *APLP2* and one was shared by *APP* and *APLP2*; the group spanned 24 reference proteins (Extended Data Fig. 8c). Both examples supported a gene-level association without identifying a single protein form. For butyrylcholinesterase (BChE), encoded by *BCHE*, the estimated log₂ fold change shifted from −0.28 to −0.03 after we summed each observed peptide once per sample, and the association no longer met nominal significance (Fig. 4d). All ten peptides were unique to the gene and compatible with five reference proteins (Extended Data Fig. 8c). In the Swedish cohort, the reported *MASP1* association lost statistical support when we tested the complete group of compatible proteins encoded by *MASP1* and *C1S*.

These changes in molecular attribution also affected pathway enrichment conclusions. In the primary replication analysis across the three Alzheimer’s disease cohorts, recomputing disease associations for complete compatible groups and counting each group once reduced the number of significant Reactome pathways^35^ from 30 under conventional reporting to eight (Extended Data Fig. 8d). Further restricting the analysis to groups assigned to one gene, while allowing unresolved protein forms, retained three pathways (aerobic respiration and respiratory electron transport, metabolism of amino acids and derivatives, and their parent, metabolism). No pathway remained significant when analysis was restricted to groups supported at the level of a single protein. Gene-specific evidence therefore retained disease-relevant pathway enrichment without resolving one protein form.

To test whether these effects extended to an independent disease study, we reassessed two Parkinson’s disease cerebrospinal-fluid cohorts from Rotunno et al. (196 participants; PXD011216),^36,37^ using disease-control tests fitted within each cohort and adjusted for processing set only. Of 245 cohort-level claims selected at nominal *P* ≤ 0.05, 151 (61.6%) retained support for the named gene and seven (2.9%) were supported only at the gene-group level (Fig. 4a, right). Another 83 (33.9%) lost statistical support (62, 25.3%) or combined opposing peptide changes (21, 8.6%). Four (1.6%) could not be evaluated owing to missing gene assignments. In both diseases, about one-third of cohort-level claims therefore lost statistical support or combined opposing peptide changes. In 27 (11% of 245) Parkinson’s disease claims, peptides reported under a single reference protein were compatible with at least two genes (Fig. 4b, right). Conventional *P* values again overlapped across attribution categories (Fig. 4c, right).

Under conventional reporting, ten protein groups changed in the same direction across the two Parkinson’s disease cohorts, with a false-discovery rate of at most 5% in one and nominal *P* ≤ 0.05 in the other (Extended Data Fig. 8b). We summed each distinct peptide once per sample across the compatible proteins and reapplied the same cohort tests. Two associations retained support for the named protein and three supported one gene with the protein form unresolved. Two of the seven components screened for direction were flagged for opposing peptide changes within a cohort. Of the three that failed the replication criteria, two lost nominal significance in one cohort and one no longer passed the 5% false-discovery threshold in either cohort (Supplementary Data, Results).

Two examples distinguish opposing peptide responses from loss of statistical support (Fig. 4d). N-cadherin, a calcium-dependent adhesion protein of the nervous system encoded by *CDH2*, showed lower estimated gene-level abundance in both cohorts. However, its twelve measurable peptides in the first cohort changed in opposite directions: eight decreased and four increased (Extended Data Fig. 8c). In contrast, the association assigned to *LRP1*, a receptor involved in amyloid-β clearance, lost statistical support after its gene-specific peptide quantity was recalculated (Fig. 4d). A significant aggregate change could therefore conceal opposing changes among peptides assigned to the same gene. No Reactome pathway survived correction in the primary set of replicated Parkinson’s disease associations (Supplementary Data, Results). Peptide-level reassessment therefore revised the molecular attribution of disease associations and the resulting pathway enrichment, while retaining associations supported at the gene level.

### Conserved sequence underlies sharing

To determine how far sequence identity extends around shared peptides, we examined shared peptides from a subset of 36 PeptideAtlas searches from 28 human studies (Extended Data Fig. 9a). We selected 21,748 shared peptides of at least nine residues, each present in at least two sequence-verified AlphaFold models with confident predictions in the peptide region, encompassing 9,804 models. This yielded 449,293 candidate comparisons, counting each shared peptide separately for each compatible protein pair. After excluding pairs with identical full-length sequences, we measured the longest uninterrupted identical region containing the shared peptide in 443,277 comparisons. Sequence identity extended well beyond the peptide itself, with uninterrupted matches spanning a median of 89 residues overall and 39 residues between proteins encoded by different genes (Extended Data Fig. 9b).

We used structural alignments to ask whether shared peptides lay in similar local structures (Fig. 5a,b). Requiring complete flanks of ten residues on each side and sufficient mean prediction confidence across the peptide and flanks left 399,400 comparisons, including 209,516 between proteins encoded by different genes (Extended Data Fig. 9a). After alignment on the shared peptide, median Cα displacement in these cross-gene comparisons was approximately 0.09 Å within the peptide, 0.43 Å at 20 residues before the peptide start and 0.42 Å at 20 residues after the peptide end (Fig. 5b; Extended Data Fig. 9d). Fewer protein pairs contributed at the outer positions because some proteins ended before reaching those positions. Flanking structures were most similar where their sequences matched most closely. Taking one median per peptide in each identity class, flank backbone root-mean-square deviation (RMSD) fell from 4.75 Å at 0–20% identity to 0.34 Å at 80–100% identity, the class that accounted for 91.4% of all structural comparisons (Extended Data Fig. 9c).

**Fig. 5.**
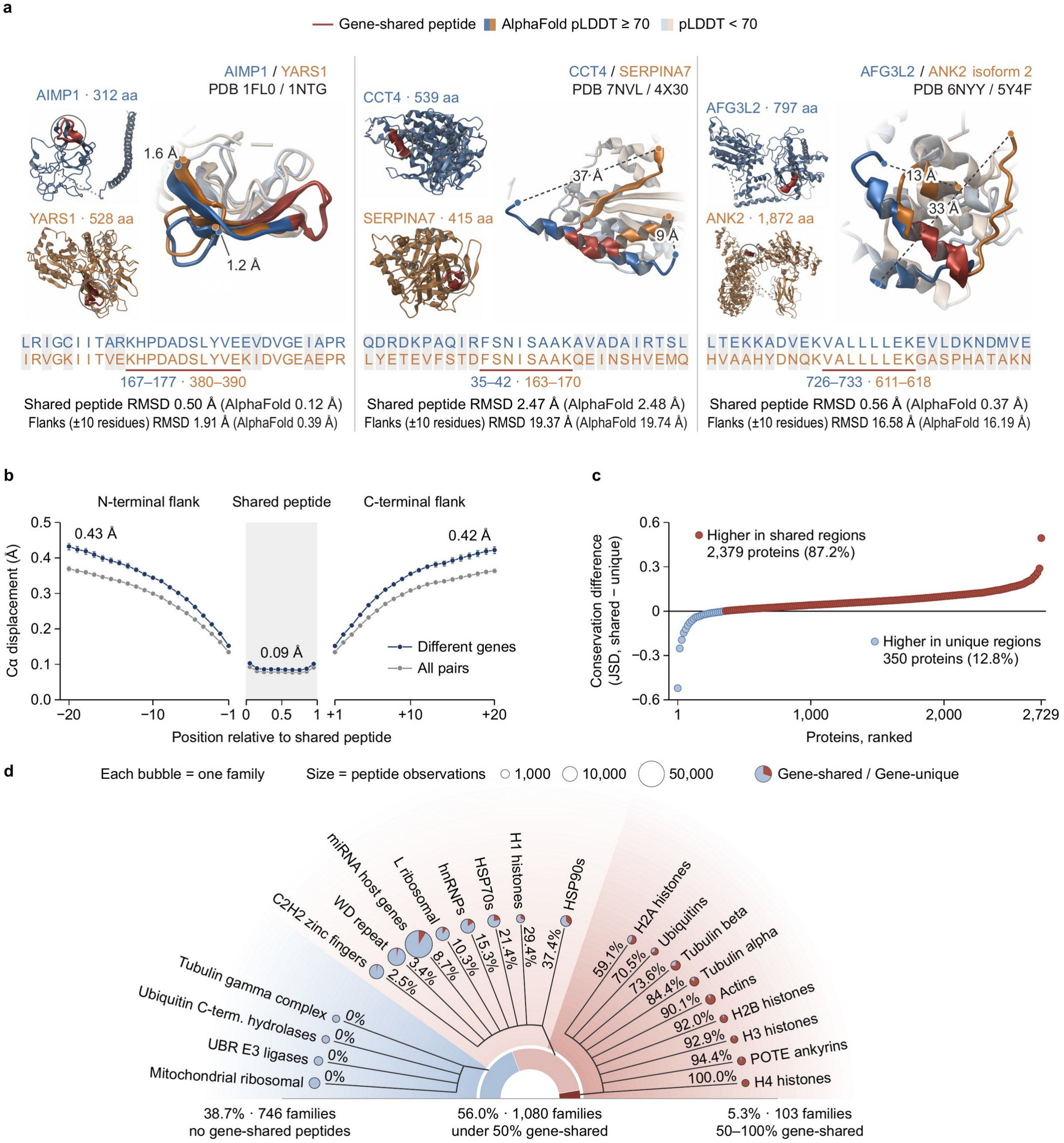
| Structural context, conservation and family distribution of Gene-shared peptides. **a**, Three illustrative protein pairs encoded by different genes and sharing an observed peptide (red). Local views overlay AlphaFold models^41–43^ and experimental structures, superposed^44^ on the peptide backbone; paler colour indicates pLDDT<70. Shared peptide and ±10-residue flank backbone RMSDs are shown for experimental structures, with AlphaFold values in parentheses; flanks are not refitted. Dotted lines show terminal-flank Cα-Cα distances after peptide-backbone superposition. The two eight-residue examples fall outside the length range in b. The Studies sheet lists the PDB accessions and chains for the three protein pairs. **b**, Median Cα displacement around shared peptides of at least nine residues, for 209,516 different-gene comparisons (blue) and all 399,400 comparisons, including same-gene forms (grey). Error bars show 95% confidence intervals from 1,000 bootstrap resamples of whole shared peptides. The peptide is the superposition reference; its low displacement is built in. **c**, Protein-level difference in mean conservation between gene-shared and gene-unique peptide occurrences, measured by JSD in vertebrate alignments. Positive values indicate greater conservation of gene-shared occurrences; positional information is not retained. **d**, Distribution of gene-shared and gene-unique peptide observations across HGNC gene families. Bubbles show selected families; red and blue indicate gene-shared and gene-unique fractions, and bubble area scales with the number of distinct peptide sequences counted separately by database search and family. Peptides mapping to overlapping families are counted in each. The inner ring classifies all 1,929 families by gene-shared fraction (0%, >0-<50% or ≥50%).

Three protein pairs encoded by different genes illustrate the range of structural contexts in which identical peptides occur (Fig. 5a). We aligned each pair on its shared peptide and measured backbone RMSD within the peptide and across ten flanking residues on each side. In experimental structures, AIMP1, an auxiliary component of the multisynthetase complex, and cytoplasmic tyrosyl-tRNA synthetase YARS1 had corresponding oligonucleotide/oligosaccharide-binding (OB) folds, with shared peptide and flank RMSDs of 0.50 and 1.91 Å, respectively. The chaperonin subunit CCT4 and the thyroid hormone carrier thyroxine-binding globulin (SERPINA7) had distinct folds and functions, with RMSDs of 2.47 Å for the shared peptide and 19.37 Å for the flanks. In the mitochondrial protease AFG3L2 and the cytoskeletal adaptor ankyrin-B (ANK2), the shared peptide fitted closely (0.56 Å) but the flanks diverged (16.58 Å). AlphaFold models showed the same pattern, with flank RMSDs of 0.39, 19.74 and 16.19 Å for the three pairs (Fig. 5a). Identical peptides can therefore adopt similar backbone conformations in proteins with different flanking structures and biological functions.

We then asked whether gene-shared peptide regions are more evolutionarily conserved than gene-unique regions within the same human protein. We averaged Jensen-Shannon divergence (JSD), which measures deviation from the background amino-acid distribution, across each region, with higher values indicating greater conservation (Fig. 5c). Gene-shared peptides generally came from the more conserved regions of the same protein, with higher mean JSD in 2,379 of 2,729 analysable proteins (87.2%) and lower mean JSD in 350 (12.8%). The median within-protein JSD difference was +0.059 (95% confidence interval +0.056 to +0.061; Extended Data Fig. 10a,b). The greater conservation of shared regions persisted when both classes were restricted to 10–21 residues (median difference +0.056 across 2,134 proteins) and when proteins with few evaluable regions were progressively excluded (Extended Data Fig. 10c).

Peptide sharing varied markedly across the 1,929 protein families curated by the HUGO Gene Nomenclature Committee^38,39^ (Fig. 5d). The median family had 1.5% gene-shared peptide observations, and 746 families (38.7%) had none, while 103 (5.3%) were at least half gene-shared. The pattern persisted among the 1,413 families with at least 30 peptide observations (Extended Data Fig. 10d). For histones H2B, H3 and H4, actins and the POTE ankyrin domain family, shared peptides accounted for 90.1 to 100% of observations, so few observations could identify a single source gene (Fig. 5d).

## Discussion

In the full collection of 87 analysed datasets from 32 human studies, 56.9% of represented genes had gene-shared peptides. These peptides accounted for fewer than one in twenty of the 1.54 million sequences examined (Fig. 1b). When an abundance estimate includes shared peptides, a statistically well-supported change can still leave open which proteins contributed to the signal. Our framework assesses the evidence for a change and how specifically it can be attributed, allowing associations to be reported at the protein, gene or gene-group level supported by the observed peptides.

Reassessing the peptide evidence changed both the statistical support for disease associations and the molecular candidates they implicated. About a third of conventionally selected cohort-level claims in each of the Alzheimer’s and Parkinson’s studies lost statistical support or combined opposing peptide changes (Fig. 4a). The Swedish cohort yielded most of the protein-group associations passing the 5% false-discovery threshold across the three Alzheimer’s cohorts. Among the 304 Swedish groups that also met the fold-change threshold, only 38 (12.5%) retained support for the conventionally reported protein (Extended Data Fig. 8a). Of the ten Parkinson’s disease protein groups that met the replication criteria under conventional reporting, two retained support for the reported protein and three retained gene-level support with the protein form unresolved (Extended Data Fig. 8b). For the replicated Alzheimer’s disease associations, gene-level evidence still supported enrichment of respiratory and amino-acid metabolism pathways, preserving a biological interpretation while individual protein forms remained unresolved (Extended Data Fig. 8d).

Defined proteome mixtures show why accurate peptide measurements can yield different estimates for the proteins that contributed to them. Peptide ratios were generally accurate (Fig. 3c), and shared peptides often gave stronger signals across the human datasets analysed (Fig. 3a,b), consistent with contributions from multiple proteins. However, gene-unique evidence did not eliminate uncertainty in allocating shared signal. Five gene-unique peptides distinguished yeast *ADH5*, yet its allocated signal varied 333-fold depending on whether none or all of the compatible shared signal was assigned to it (Fig. 3d). This dependence on allocation also affected relative abundance rankings. Relative to estimates from gene-unique peptides alone, at least one allocation rule moved 2,042 of 10,173 represented genes (20.1%) to a different rank decile, including 188 by at least three deciles (Extended Data Fig. 6). Source-specific evidence also limited unsupported protein identifications. In a separate mixture experiment, requiring protein-unique peptide evidence withheld 80.9% of individual-protein claims assigned to absent organisms while retaining shared evidence at the protein-group level (Fig. 3e,f).

Conserved sequence can limit what additional peptide coverage resolves. Gene-shared regions tended to be more evolutionarily conserved than gene-unique regions of the same protein, and shared peptides often lay within extended identical stretches. Flanking structures were most similar where their sequences matched most closely (Fig. 5b,c; Extended Data Fig. 9b,c). Measuring another peptide within the same identical stretch can leave the same proteins as possible sources. This is especially consequential in several histone families, actins and the POTE ankyrin domain family, where few observed peptides distinguish individual genes (Fig. 5d). A change in the signal from the peptide shared by the mitochondrial protease AFG3L2 and the cytoskeletal adaptor ankyrin-B could motivate hypotheses about mitochondrial proteolysis or cytoskeletal organisation, depending on which protein contributed to the signal (Fig. 5a).

Resolving these sources requires distinguishing peptide evidence. Stricter filters reduced reported ambiguity by removing evidence, and additional proteases recovered little of the gene-unique evidence missing after trypsin (Fig. 2). Most genes that remained unresolved after all six digests had predicted gene-unique peptides (Extended Data Fig. 4c), providing specific candidates for deeper or targeted measurements. Real-time acquisition methods can prioritise specified peptides for fragmentation over more intense precursors.^40^ Using peptide-to-protein mappings to favour those that distinguish competing sources could direct instrument time towards resolving the proteins contributing to biological change. Where the tested cleavage rules predict no distinguishing peptides, other proteases, middle-down analysis of larger fragments generated by limited proteolysis or intact-protein measurements could capture sequence differences between candidates.

To help researchers identify peptides that distinguish candidate proteins, we developed the Human Protein Attribution Atlas, which traces observed peptides to compatible proteins and genes. The Attribution Workbench tests for abundance differences between groups and shows how the results depend on how shared peptides are handled. The resources help researchers assess source specificity across a study and prioritise candidates for follow-up experiments. Evaluating proteome-wide methods by the sources they resolve as well as the peptides they detect would help turn more discovery-scale associations into precise hypotheses about which proteins change and how they contribute to disease.

## Methods

### Proteomics dataset collection and eligibility

We assembled 87 analysed datasets from 85 database searches across 32 human studies. Each dataset contained the identified peptide sequences evaluated together. Of the 70 Human PeptideAtlas searches (2026-01, build 607)^45,46^, one pooled three cell lines from Hendriks et al.’s SUMO proteomics study (PXD008003)^47^. We evaluated the deposited peptides for HEK293, HeLa and U2OS separately and excluded 1,730 sequences without a cell-line assignment. The other 15 searches covered Bekker-Jensen et al.’s MCF7 and HeLa experiments (PXD004452)^48,49^, eight tandem mass tag (TMT) sets from a plasma study (PXD061144)^32^, Alzheimer’s disease cerebrospinal fluid (PXD016278)^33,34^, Parkinson’s disease cerebrospinal fluid (PXD011216)^36,37^ and prefrontal cortex in Parkinson’s disease (PXD030142)^50^. The run and spectrum totals in Fig. 1b cover the 70 PeptideAtlas database searches. The Studies sheet in Supplementary Data lists the sources and acceptance rules for each dataset.

We used peptide identifications accepted by PeptideAtlas and required direct MS/MS evidence for the MCF7 and HeLa experiments and the three SUMO-study cell lines. Supplementary Methods give the filters for each source.

Reference-scope, protein-family, structural and conservation analyses used a subset of 36 PeptideAtlas searches from 28 studies (the 36-search subset). Searches were selected across strata defined by protease, instrument and search depth (Supplementary Methods), with the three SUMO-study cell lines retained as a single pooled PeptideAtlas search. The prevalence collection expanded this subset by adding 34 searches from the six-protease cell-line series of Sinitcyn et al. (PXD024364)^7^ and 15 reanalysis searches from the deposited studies described above.

### Reference proteome mapping

Peptide sequences were matched to 42,532 reviewed Swiss-Prot human entries, including isoforms, from the Human PeptideAtlas build 607 reference FASTA (snapshot identifier THISP_2025-11-01).^45,46^ After removing modification annotations, we retained every reference protein containing the peptide as an exact substring, treating isoleucine and leucine as equivalent. Reported sequences differing only at these residues were counted separately. We repeated the analysis requiring exact isoleucine and leucine matches (Supplementary Data, Checks).

Reference proteins were assigned to genes using HGNC annotations checked against UniProt,^51^ NCBI^52,53^ and Ensembl^54^ cross-references. Entries established to represent multiple loci retained all assigned loci, whereas conflicting gene assignments were classified as unresolved. Non-HGNC loci were retained as candidate peptide sources when classifying specificity and constructing groups but excluded from represented-HGNC-gene totals. HGNC records^38,39^ dated 23 August 2026 were linked to MANE GRCh38 v1.5.^55^ Annotation exceptions are specified in Supplementary Methods.

### Peptide specificity classification

Peptide specificity was classified independently at the protein and gene levels. A protein-unique peptide matched one reference protein and a protein-shared peptide matched more than one. A gene-unique peptide matched one established gene or locus with no unresolved entry, and a gene-shared peptide matched at least two established genes or loci. Gene identity was unresolved when a peptide matched one established locus and at least one unresolved entry, or only unresolved entries. Unmapped sequences were recorded separately (Extended Data Fig. 3a). Protein-shared peptides could be gene-unique, and protein-unique peptides could be gene-shared through multi-locus entries. We classified each distinct reported sequence once against the full reference. Within each analysed dataset, each distinct reported sequence was counted once. The same sequence could contribute one observation to each dataset in which it was detected.

### Sharing-group analysis

Within each analysed dataset, we constructed separate graphs for genes or loci and reference proteins. A gene-shared peptide connected all of its compatible established loci, and a protein-shared peptide connected all of its compatible reference proteins, using the sequence-matching rule above. The connected components defined the groups. Each peptide retained only its direct matches. Group occurrences were counted separately in each analysed dataset.

A reference protein was distinguished by at least one accepted protein-unique peptide in the same analysed dataset, and a gene by at least one accepted gene-unique peptide. Each group occurrence was classified according to whether all, some or none of its members were distinguished. Across analysed datasets, entities with shared peptides were classified as always, sometimes or never distinguished according to unique evidence in all, some or none of the datasets in which they had shared peptides. We compared the one-peptide rule with a requirement of two distinct gene-unique peptides in the 36-search subset. Each illustrated network depicted one complete group occurrence. Peptides were aggregated as ×N only when their complete compatible-protein sets were identical. The Studies sheet in Supplementary Data records the source dataset for each network.

### Assignment of molecular reporting levels

A result could be reported at the level of a single reference protein when the contributing peptide evidence distinguished that entry, or at the gene level when it distinguished one locus but left the protein form unresolved. Evidence compatible with multiple loci that could not be distinguished was reported at the level of the compatible gene group. Unresolved gene assignments were recorded separately. Each result retained its compatible reference proteins and genes. When only the molecular annotation changed, we retained the measured quantity and original statistics. When the set of contributing peptide sequences changed, we recomputed both. Disease-specific reconstruction and reporting criteria are given under Disease-association testing and Attribution of disease associations.

### Calculation of gene-sharing prevalence

For collection-wide prevalence, we counted each represented HGNC gene once and recorded whether it had gene-shared peptides in at least one analysed dataset. In Fig. 1b, each gene category is shown as a percentage of all represented HGNC genes. For Fig. 1e, we divided the number of represented genes with gene-shared peptides by the total number of represented genes in each dataset and summarised the proportions by their median across the 87 analysed datasets. Study-omission and collection-composition sensitivity analyses are specified in Supplementary Methods. Reference-scope sensitivity compared the reviewed reference with all searched entries assigned to established loci in the 36-search subset.

### Peptide-count and length filtering

We applied minimum thresholds of 1 to 10 distinct observed peptide sequences per gene and minimum observed peptide lengths of 7 to 30 residues in separate analyses across the full collection. Peptide specificity classes remained fixed according to the full reference. A gene instance was defined as one gene represented in one analysed dataset by at least one compatible observed sequence. Non-HGNC candidate sources remained in the mappings and groups. After filtering, group outcomes were classified as loss of all members, retained ambiguity, retained members distinguished by gene-unique evidence, or a single retained member without gene-unique evidence (Fig. 2a).

### Protease-digest comparison

The six-protease cell-line series comprised aliquots of one lysate from each of six cell lines, digested separately with trypsin, Lys-C, Glu-C, Lys-N, Asp-N or chymotrypsin and analysed in separate LC–MS/MS runs, yielding 36 digest datasets included in the collection. Peptide identifications were mapped to the same reference FASTA and classified for specificity as described above.

For each digest, we calculated percentages relative to all genes represented in that digest. Protease combinations were evaluated within each cell line using the fixed set of genes represented after trypsin digestion. All 32 trypsin-inclusive combinations, from trypsin alone to trypsin plus five additional digests, were evaluated. For each number of added digests, the combination maximising recovery of gene-unique evidence was selected post hoc. Recovery was the proportion of baseline genes lacking gene-unique evidence after trypsin that acquired such evidence when additional digests were included.

Using the one-peptide rule defined under Sharing-group analysis, genes were classified across digests as always, sometimes or never distinguished according to whether gene-unique evidence was present in all, some or none of the digests in which they had gene-shared peptides. Class percentages were calculated within each cell line and summarised by the median across the six cell lines.

### Peptide subsampling

Within each cell line, we drew 200 random subsamples from each digest without replacement, matching the smallest peptide count. Subsampling percentages were summarised by their median and the 2.5th and 97.5th percentiles with linear interpolation. We compared each alternative protease with trypsin using the cell line as the unit of comparison (Supplementary Methods). In the matched-depth control, we drew a second, equally sized trypsin subsample without replacement from the peptides withheld from the first. Recovery was calculated among genes lacking gene-unique evidence in the first trypsin subsample.

### In silico protein digestion

Theoretical digests used complete cleavage without missed cleavages and retained peptides of 9 to 40 residues. Cleavage before proline was suppressed for proteases cleaving C-terminal to specified residues. We applied the cleavage rules before sequence matching (Supplementary Methods). Predicted peptides were classified for gene specificity as described above. In the final Never distinguished class, gene-unique evidence was classified as observed if detected in any of the six digests, predicted but unobserved if absent from all six digests but predicted under the tested rules, or unpredicted if neither observed nor predicted (Supplementary Data, Results). The residual-gene analysis included only genes lacking observed gene-unique evidence across all six digests.

### Peptide intensity comparison

For each dataset-specific quantitative unit, the median log₂ intensity of gene-unique peptides was subtracted from that of gene-shared peptides, using positive intensities after removing reverse hits and contaminants. Units comprised patients (including those in two serum cohorts^56^), donors, cultures, acquisitions, MaxQuant experiments^48,49,57^, a light stable-isotope-labelling-by-amino-acids-in-cell-culture (SILAC) channel^58–60^ and TMT sets^61^ (Supplementary Methods and Supplementary Data, Studies). For the LFQbench defined-ratio mixture (PXD002952)^29,30^, we took the median across five analysis pipelines. HeLa S3 units represented separate acquisition arms of one digest. Each dataset group was analysed independently.

### Peptide ratio-error analysis

The ProteoBench^62^ defined-ratio mixture (PXD028735)^27,28^ comprised protein digests from *Homo sapiens*, *Saccharomyces cerevisiae* and *Escherichia coli* mixed at defined ratios in two conditions (A and B), with expected log₂ B/A ratios of 0, −1 and +2, respectively, and three acquisitions per condition. Methionine-oxidation states were summed on the linear scale for each peptide-charge pair. Requiring at least two positive values in each condition retained 52,686 peptide-charge measurements. Cross-species-compatible peptides were excluded. We restricted matches in the ProteoBench FASTA to positions allowed by the recorded DIA-NN 2.6.1 search settings.^63^ The search allowed peptides of 7–30 residues, cleavage after lysine or arginine except before proline, at most one missed cleavage and no removal of the initiator methionine. Ratio error was the absolute difference between the observed and expected species-specific log₂ ratios. Regression retained oxidation states separately, giving 53,358 precursor-form measurements. Ordinary least squares compared gene-shared with gene-unique measurements, adjusting for mean log₂ intensity and species. Inference used CR1 covariance^64,65^ clustered by stripped peptide sequence across 48,073 clusters, with Student t inference using the number of clusters minus one degree of freedom. Percentage excess fold error was calculated as 100 × (2*^β^* − 1), with the same transformation applied to the lower and upper 95% confidence limits for *β*. Supplementary Methods describe the oxidation treatments and error thresholds.

Each of the six LFQbench acquisitions was analysed with DIA-Umpire,^66^ OpenSWATH,^67^ PeakView, Skyline^68^ and Spectronaut.^69^ The pooled ratio-error model used 93,474 peptide–pipeline measurements in 21,995 peptide clusters and included gene-sharing class, intensity, species and pipeline indicators. Inference used peptide-clustered CR1 covariance and a Student t distribution with degrees of freedom equal to the number of peptide clusters minus one. For LFQbench, we allowed matches at any position in the study search database.

### Shared-signal allocation analysis

The same peptide intensities were evaluated under four schemes. We retained only source-unique signal, divided shared signal equally among compatible sources, divided it in proportion to their unique evidence, or counted the full shared signal for each compatible source. If no compatible source had unique signal for a shared peptide, we omitted that component from proportional allocation in that acquisition. For Extended Data Fig. 6, we pooled unique signal across six acquisitions and left such peptides unallocated if all weights were zero.

For Fig. 3d, we counted genes encoding the same reference protein together. A peptide matching that protein alone contributed its signal once. Each shared peptide’s non-negative allocations among compatible genes summed to its measured intensity. The minimum for each represented gene was its unique signal. The maximum also included all compatible shared signal. Allocation dependence (%) in condition A was 100 × (maximum − minimum)/maximum. We ranked allocation dependence among represented genes with positive signal in condition A and shared signal among all represented genes with allocation ranges. We ranked genes in ascending order, breaking ties in dependence by shared signal and then by identifier, and ties in shared signal by identifier.

### Protein attribution in defined mixtures

The iPRG-2020 defined-organism mixture (PXD034795)^31^ comprised four biological replicate mixtures prepared from independently grown cultures of T4-infected *E. coli*, *Salmonella enterica* and *Bacillus subtilis*, combined in approximately 48:48:4 proportions by culture volume. Each mixture was measured once. Accepted peptide-spectrum matches (PeptideProphet^70^ probability ≥0.99) were counted per unmodified peptide. For peptides with a positive count and at least one compatible database record, the count was divided equally among all records containing the peptide sequence in the original study search database, iPRG2020.fasta, which contained 26,748 protein records including contaminants. We first reported every compatible protein with a positive allocated count. Attribution-aware reporting named proteins supported by at least one observed protein-unique peptide individually and retained the remaining compatible candidates in unresolved groups. Supplementary Methods describe how we identified assignments to absent organisms.

### Peptide and antibody-assay comparison

We compared paired mass-spectrometry and proximity-extension assay measurements from 88 participants in the plasma proteomics study.^32^ Peptide forms were reclassified for gene specificity using only positions allowed by the original search settings. Target assignments, correlations and model specifications were retained. Each peptide-form/assay correlation required at least 15 participants with complete paired measurements. Disagreement was defined as one minus the Spearman correlation^71^ between each peptide form and its target assay. For targets represented by both peptide classes, we compared disagreement within each target. We subtracted target means from both disagreement and the sharing indicator and fitted a regression with an intercept. Inference used target-clustered CR2 covariance^72,73^ and Satterthwaite degrees of freedom.^72,74^ Benjamini–Hochberg adjustment^75^ covered the six estimable tests in the prespecified control family. The revised-class refit was post hoc. Supplementary Methods describe eligibility, the prespecified primary analysis and comparisons across targets and mapping rules.

### Disease-association testing

Published cerebrospinal-fluid datasets were reanalysed using their original cohorts and disease-control comparisons. Bader et al.’s Alzheimer’s disease study comprised 197 participants (cases/controls: Sweden, 29/31; Berlin, 33/50; Magdeburg/Kiel, 26/28). We retained one acquisition per participant, excluding 13 of 210 deposited acquisitions. Rotunno et al.’s Parkinson’s disease study comprised 196 participants (cases/controls: cohort 1, 53/72; cohort 2, 28/43). A complete peptide-evidence component was the connected set of compatible reference proteins linked through observed peptides. Within each cohort, we counted one association per reported gene within a protein group, or one for a group without a reported gene. Multiple associations could map to the same component.

For Alzheimer’s disease, deposited PEP.Quantity values were already peptide-level quantities repeated across precursor rows. For each stripped peptide sequence and acquisition, repeated nonmissing values were required to agree and were counted once. For Parkinson’s disease, DIA-NN^63^ precursor quantities were first summed by stripped peptide sequence within each acquisition. In both studies, component quantities summed each distinct compatible peptide once per acquisition on the linear scale, with shared signal left unallocated among individual proteins. Sums used available measurements. All-missing sums remained missing, without imputation. We used deposited protein-group quantities for Alzheimer’s disease and those from our DIA-NN reanalysis for Parkinson’s disease. Peptide, component and protein-group quantities were tested using the same study-specific models.

Within each Alzheimer’s disease cohort, positive quantities with finite log₂ values and available covariates were modelled by ordinary least squares with diagnosis, age standardised within cohort and sex as predictors. Two-sided Student *t* tests of the diagnosis coefficient (*n* − 4 degrees of freedom) required at least ten observations and both groups; singular designs were excluded. Parkinson’s disease models included diagnosis and processing-set indicators, required at least eight observations in each group, positive residual degrees of freedom and nonzero within-group variance, and used two-sided Wald *z* tests. Benjamini–Hochberg adjustment^75^ was applied to finite *P* values separately by cohort and entity type.

Broad reassessment included associations with original nominal *P* ≤ 0.05 and nonmissing effect estimates. The separate Swedish selection required Benjamini–Hochberg^75^ false-discovery rate ≤5% and an increase or decrease of at least 1.2-fold. Parkinson’s disease cross-cohort selection required false-discovery rate ≤5% in one cohort, nominal *P* ≤ 0.05 in the other and concordant direction. Primary Alzheimer’s disease replication required availability in all three cohorts, false-discovery rate ≤5% in at least one, nominal *P* ≤ 0.05 in at least two and the same direction in all three. Broader meta-analytic sets were analysed separately as sensitivities.

### Attribution of disease associations

Peptides were remapped using the study-specific references and search eligibility criteria. Alzheimer’s disease mappings used 2018 UniProt records or sequence-identical current entries. Missing or conflicting gene assignments remained unresolved. In the broad reassessment, a complete-component association was retained when its nominal *P* ≤ 0.05 and its effect direction matched the original result. “Named gene supported” also required at least one gene-unique peptide for the reported gene with a finite, non-zero effect estimate in that direction. This criterion used effect direction regardless of the peptide’s individual *P* value. The category combines the two named-gene outcomes with and without a resolved protein form.

For the broad reassessment (Fig. 4), unresolved mappings and opposing peptide effect estimates took precedence over component retention and named-gene support. Opposing estimates required at least four finite, non-zero effects from gene-unique peptides for the reported gene, at least two in each direction and fewer than 80% in the larger direction. Retained associations lacking concordant gene-unique effect estimates for the reported gene were reported for the compatible gene group. Extended Data Fig. 8a,b used cohort-specific rules for retention and opposing changes, as described in Supplementary Methods. Protein-level support required a retained association, a resolved gene identity and a single compatible reference protein.

### Pathway enrichment analysis

We tested Reactome^35,76,77^ release 97 pathways containing 5 to 500 eligible members in the quantified background for each representation. Members were reported genes or complete peptide-evidence components, with each component counted once when any of its compatible genes belonged to the pathway. Alzheimer’s disease analyses compared reported genes, complete components, one-gene components and one-protein/one-gene components, each against its corresponding background. Parkinson’s disease sensitivity analyses used primary-replicated gene associations and same-direction meta-analytic component associations. Both the all-component and single-gene component foregrounds used the full quantified-component background. Upper-tail hypergeometric tests used Benjamini–Hochberg adjustment^75^ separately by analysis and representation. The Results sheet in Supplementary Data gives pathway counts for the primary replication analyses. Supplementary Methods describe the pathway-membership sensitivity analysis.

### Protein-family observation counting

Protein-family analysis used the 36-search subset and HGNC groups.^38,39^ Each distinct peptide sequence was counted once per source search within each compatible family and classified for gene sharing against the reviewed reference FASTA defined above. Within-family sharing percentages were calculated as shared observations divided by the sum of shared and unique observations. Sensitivity analysis retained families with at least 30 peptide observations under that counting rule. The HGNC category ‘Proteins encoded by multiple genes’ was excluded from biological exemplar selection (Fig. 5d and Extended Data Fig. 10d).

### Sequence and structural comparison

Structural comparisons used gene-shared peptides from the 36-search subset. AlphaFold Protein Structure Database^41,42^ version 6 models were eligible when their full-length sequences matched the corresponding reference entries exactly. Peptides were at least nine residues long and occurred in at least two such models, with mean predicted local distance difference test (pLDDT) scores^43^ of at least 70 over the peptide span. We retained the first occurrence of each distinct isoleucine/leucine-compatible residue variant and required identical residues across the compared spans. Duplicate model identifiers, isoform-suffixed accessions and pairs with identical full-length sequences were excluded. Up to ten models per peptide group were retained, ranked by decreasing span confidence, then by AlphaFold model identifier and accession. A sensitivity analysis used only models for reviewed reference entries. For each shared peptide and compatible protein pair, the peptide span was extended in both directions through identical residues to define the longest contiguous identical region. Sequence-region summaries preceded structural-flank filtering.

Identical peptide backbone atoms were superposed using Kabsch fits,^44^ with the transformation applied unchanged to flanking residues. Flank backbone root-mean-square deviation was calculated over ten residues on each side, excluding the peptide, and required complete coordinates and mean prediction confidence ≥70 across the peptide-plus-flank window. For the displacement profile, Cα displacement was interpolated to ten equally spaced normalised positions within the peptide. At each of up to 20 residues per flank, comparisons contributed where the corresponding residue was present with finite Cα coordinates in both models. Different-gene pairs required disjoint established gene sets. Median-displacement 95% intervals were obtained from the 2.5th and 97.5th percentiles of 1,000 whole-peptide bootstrap resamples.^78,79^

### Sequence-conservation analysis

Conservation analysis used peptide occurrences from the 36-search subset. Ensembl Compara^54,80^ alignments (release 116) were restricted to released vertebrate orthologues,^81^ excluding the focal human sequence and paralogues. The focal human alignment sequence had to agree exactly with the reference protein. Henikoff–Henikoff weights^82^ were calculated over alignment columns containing a residue in the focal human sequence and normalised within species. Conservation was quantified by base-2 Jensen–Shannon divergence^83,84^ between weighted amino-acid frequencies and a fixed background distribution. Eligible alignment columns required at least eight species and a Kish effective sample size^85^ of at least four based on per-species weights. Each compatible peptide occurrence was mapped to reference coordinates and scored by its mean conservation across eligible residues, requiring at least five residues and 60% of its mapped length.

Proteins required focal-sequence agreement, an eligible released orthologue and at least one evaluable gene-shared and one gene-unique peptide occurrence (Extended Data Fig. 10a); unresolved-identity peptides were excluded. Occurrence scores were averaged equally within each class, yielding one shared-minus-unique difference per protein. Inference used an exact two-sided sign test^86^ and a 95% order-statistic confidence interval for the median. The unrestricted comparison was primary when peptide-length medians differed by ≤3 residues and interquartile ranges overlapped; otherwise, the comparison restricted to the common 10th to 90th percentile length band was primary. Extended Data Fig. 10b shows both comparisons and a descriptive post hoc analysis matching lengths to within one residue. Extended Data Fig. 10c shows how the results varied with the minimum number of occurrences per class.

### Statistical testing

Tests were two-sided except for pathway enrichment. Clustering units and multiple-testing families are specified for each analysis. We excluded no samples on the basis of their outcomes. We analysed and plotted values without capping extreme values. Analysis-specific estimators and sensitivity procedures are detailed in Supplementary Methods.

### Software implementation

Core extraction used Python 3.10.12. Antibody-assay sensitivities used Python 3.11.15, NumPy^87^ 2.4.4, pandas^88^ 3.0.2 and SciPy^89^ 1.17.1. The Human Protein Attribution Atlas (v1.1.0) displays precomputed results. The Attribution Workbench (v0.9.23, statistical engine 0.9.13) compares two sample groups locally using four ways of handling shared peptides. These comparisons alone cannot isolate the effect of peptide attribution.

### AI assistance

ChatGPT, Codex and Claude assisted with language editing and the development and testing of analysis code. Fable assisted with auditing. The authors take full responsibility for the accuracy and integrity of the work.

## Data availability

The Human PeptideAtlas 2026-01 build (build 607, peptideatlas.org/builds/human)^46^ is publicly available. The Studies sheet in Supplementary Data links 87 analysed datasets to 85 searches across 32 studies and identifies the 36-search subset.

The reanalysed ProteomeXchange records (proteomecentral.proteomexchange.org) include the defined mixtures (PXD028735 and PXD002952)^28,30^, the six-protease study (PXD024364, MassIVE MSV000086944)^7^ and the iPRG-2020 experiment (PXD034795)^31^. The cell-line and tumour studies include MCF7 and HeLa (PXD004452)^49^, breast cancer (PXD000815)^60^ and two SUMO studies (PXD008003 and PXD022367)^47,90^. The serum data are from UKOPS and UKCTOCS (PXD032299)^56^. The paired plasma measurements are available from PRIDE under PXD061144 (mass spectrometry) and PAD000006 (Olink)^32^. The neurological studies cover cerebrospinal fluid in Alzheimer’s disease (PXD016278)^33,34^ and Parkinson’s disease (PXD011216)^36,37^ and prefrontal cortex in Parkinson’s disease (PXD030142)^50^. The Studies sheet also lists the Confetti HeLa study (PXD000900)^91^, the LysargiNase and trypsin comparison (PXD004447)^92^ and the N-terminal peptide enrichment study (jPOST JPST000422, PXD010551)^93^.

Other reference resources were the HGNC complete set^38,39^, downloaded on 23 August 2026; the MANE GRCh38 v1.5 summary file^55^, downloaded on 23 August 2026; Reactome^35,76,77^ version 97 (Zenodo); AlphaFold Protein Structure Database^41,42^ version 6; Ensembl Compara release 116 protein-tree alignments^54,80^; and the NCBI Taxonomy^81^. The statistical analysis plan for the plasma proteomics comparison was finalised on 10 September 2026 and will be released upon publication of the peer-reviewed article.

## Code availability

The analysis code, software environments, input tables, Human Protein Attribution Atlas and Attribution Workbench will be made publicly available upon publication of the peer-reviewed article. Before publication, we will deposit the attribution definitions, sequence-selection outputs and analysis code in a repository with a persistent identifier.

## Acknowledgements

This research includes computations using the computational cluster Katana supported by Research Technology Services at UNSW Sydney.

## Funding

This research was supported in part by the Australian Research Council through its Discovery Projects scheme (DP250101368).

## Author contributions

L.C. contributed to data interpretation, figure preparation and manuscript development. W.A.D. conceived the study, developed the methodology and computational framework, performed the data analyses, developed the software and supervised the research. Both authors contributed to the preparation and revision of the manuscript.

## Competing interests

The authors declare no competing interests.

## Materials & Correspondence

Correspondence and requests for materials should be addressed to W.A.D.

## Notes

### Competing Interest Statement

The authors have declared no competing interest.

