## Extended Data for "Peptide sharing limits protein attribution across human proteomics"

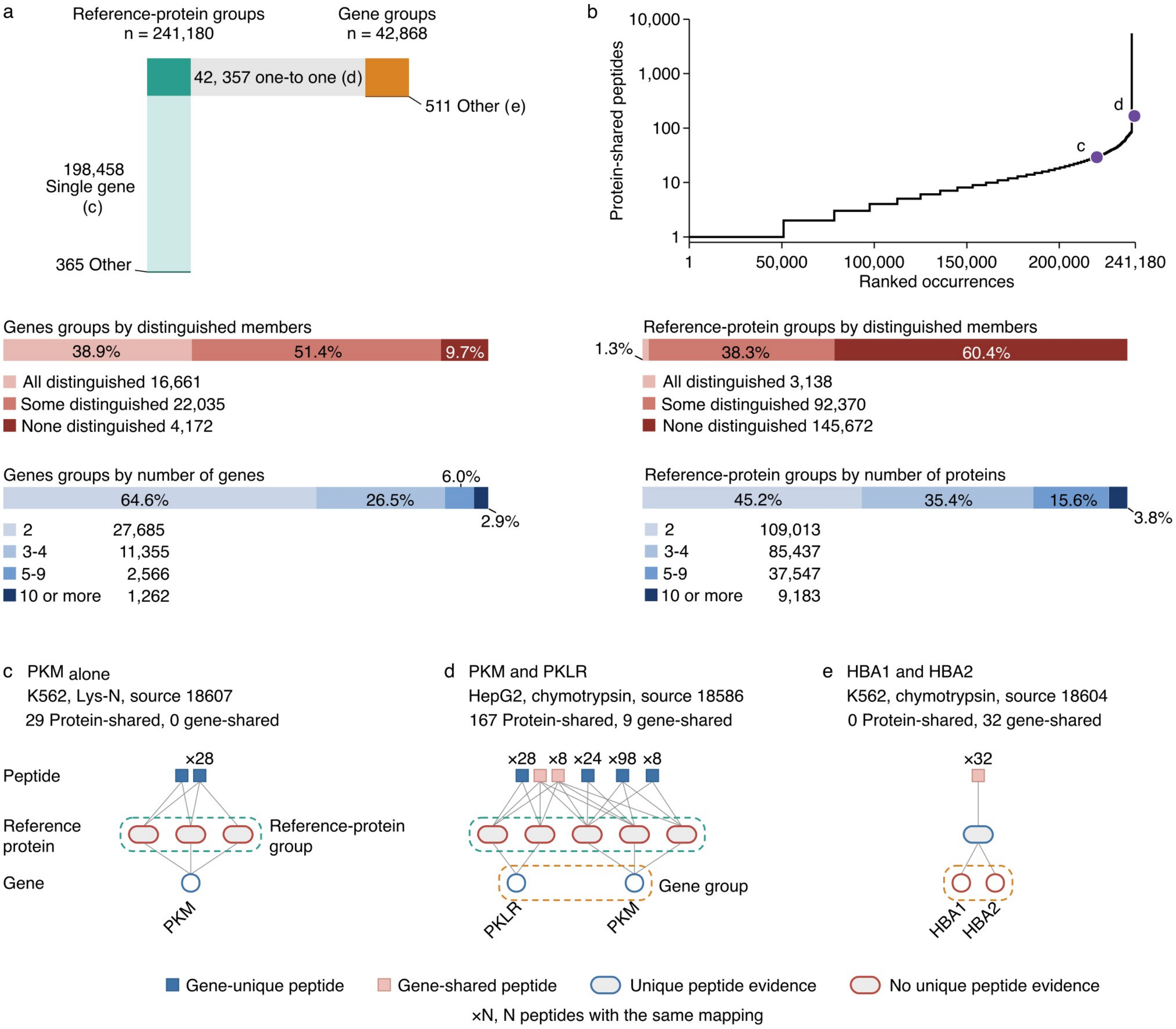


**Extended Data Fig. 1 | Reference-protein groups and gene groups across 87 analysed datasets.**

**a,** Correspondence between 241,180 reference-protein group occurrences and 42,868 gene-group occurrences (6,865 distinct gene groups). Stacked bars classify gene-group occurrences by the availability of gene-unique evidence among members and by group size. The 365 and 511 “other” correspondences represent different units, are drawn at minimum visible width and do not pair one-to-one.

**b,** Reference-protein group occurrences shown in **a**, comprising 21,109 distinct member sets, ranked by protein-shared peptide count. Stacked bars classify occurrences by the availability of protein-unique evidence among members and by group size. Within each occurrence, each distinct peptide sequence is counted once.

In **a** and **b**, “all”, “some” and “none distinguished” describe members within a single occurrence; the “Always”, “Sometimes” and “Never distinguished” classes in Fig. 1b summarize each protein or gene across datasets in which it has shared peptides.

**c–e,** Illustrative group occurrences. Squares represent peptide sequences, rounded rectangles reference proteins and circles genes. Blue and pink squares denote gene-unique and gene-shared peptides. Blue and red outlines mark the presence and absence of unique peptide evidence at that level. $\times N$ groups $N$ sequences with identical sets of compatible reference proteins. Source labels identify the database searches. **c,** Three compatible reference proteins map to *PKM*. **d,** Gene-unique peptides distinguish *PKM* and *PKLR*, while five compatible reference proteins lack protein-unique evidence. **e,** Protein-unique peptides match a single reference entry encoded at both *HBA1* and *HBA2* loci, leaving the loci unresolved.

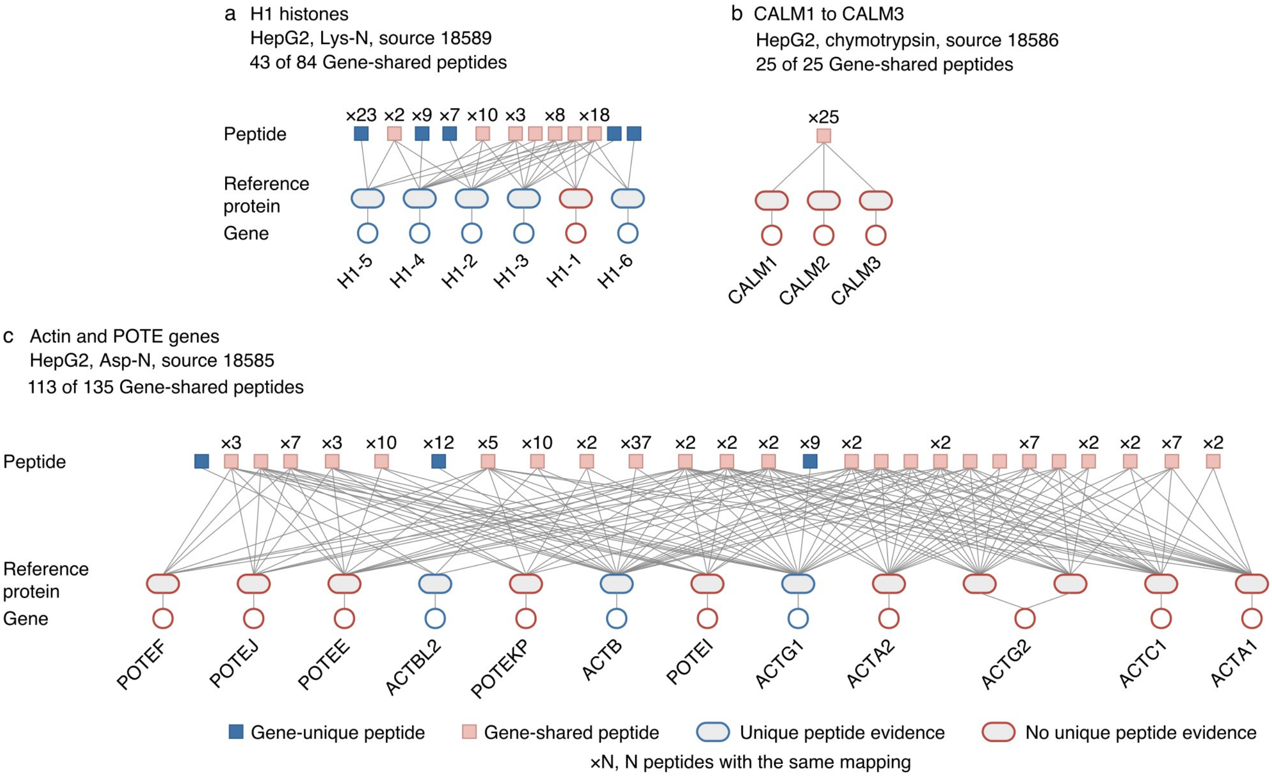


**Extended Data Fig. 2 | Peptide evidence for gene identity in three HepG2 networks.**
Each panel shows a complete group occurrence from one HepG2 digest. Source labels identify the original database searches. Panel headings give gene-shared and total peptide counts.

**a,** Histone H1 gene group in a HepG2 Lys-N dataset. Gene-unique peptides distinguish five of the six genes; *H1-1* lacks gene-unique peptide evidence under I/L-equivalent matching.

**b,** Complete *CALM1–CALM3 gene group occurrence* from a HepG2 chymotrypsin dataset. The three genes encode identical reference protein sequences, and all 25 observed peptide sequences match all three.

**c,** Complete actin–POTE gene group occurrence from a HepG2 Asp-N dataset. The 135 observed peptide sequences in 27 mapping patterns connect 12 genes through 13 reference proteins. Only *ACTB*, *ACTG1* and *ACTBL2* have gene-unique peptide evidence. The group includes the *POTEKP* pseudogene.

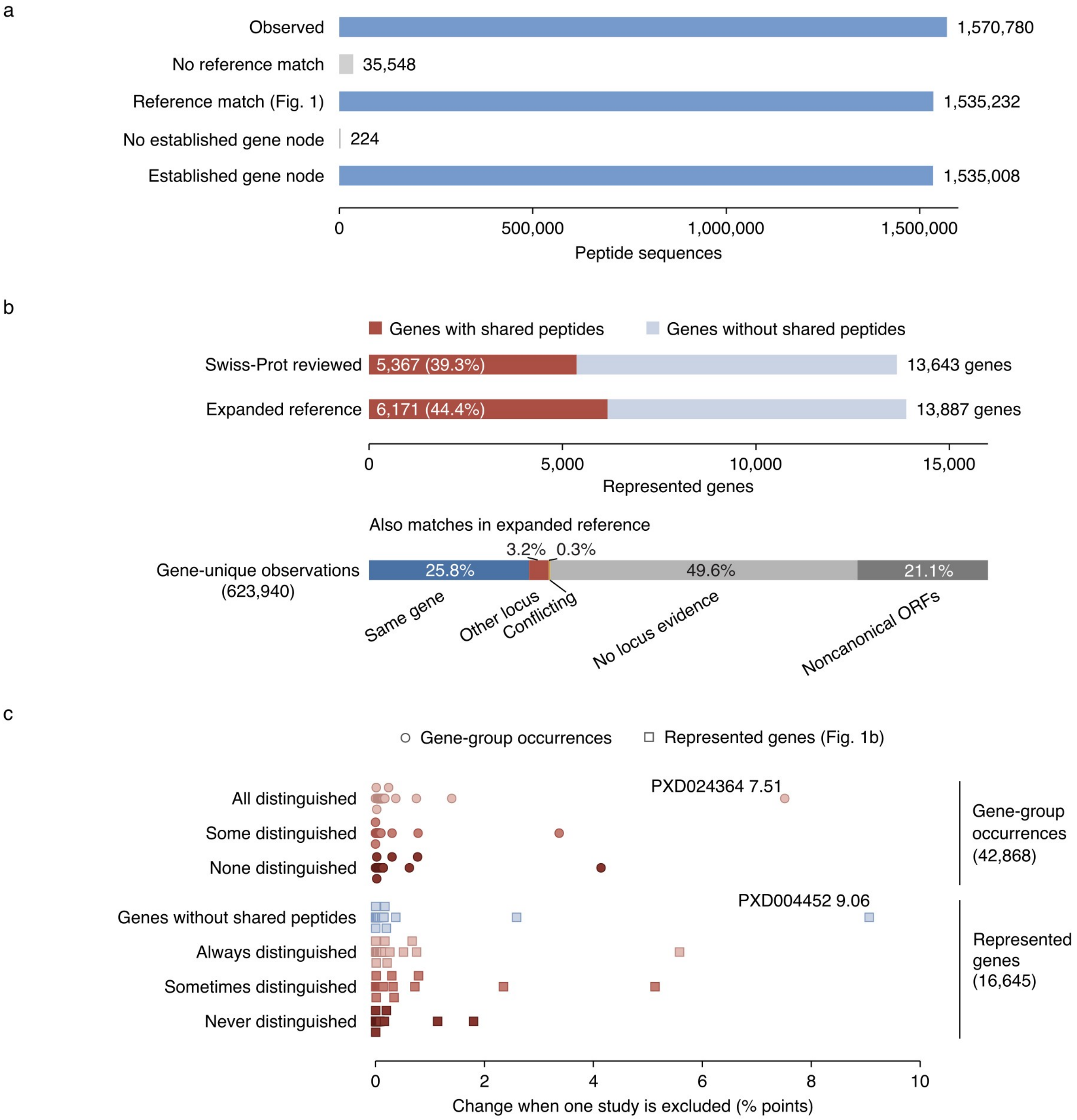



**Extended Data Fig. 3 | Reference basis and study stability of peptide sharing.**

Panels **a** and **c** use 87 analysed datasets from 85 database searches, with isoleucine and leucine treated as equivalent. Panel b uses the 36-search subset.

**a,** Counts of distinct observed peptide sequences with and without a reference match. Matched sequences are classified by whether any matching entry has an established gene locus.

**b,** Genes with shared peptides numbered 5,367 of 13,643 (39.3%) using the reviewed Swiss-Prot reference and 6,171 of 13,887 (44.4%) including all build 607 entries with an established locus. Each reference has its own represented-gene total. The lower bar classifies 623,940 gene-unique peptide observations by their additional matches in the expanded reference, counting each sequence separately in each database search. **c,** Study-omission sensitivity. Each of the 32 studies was omitted in turn and class proportions were compared with those in the full collection. Points show absolute percentage-point changes in gene-group occurrence classes (circles) and represented-gene classes (squares); denominators are the occurrences or genes remaining after each exclusion. Labels give the largest change for each measure and the accession of the omitted study.

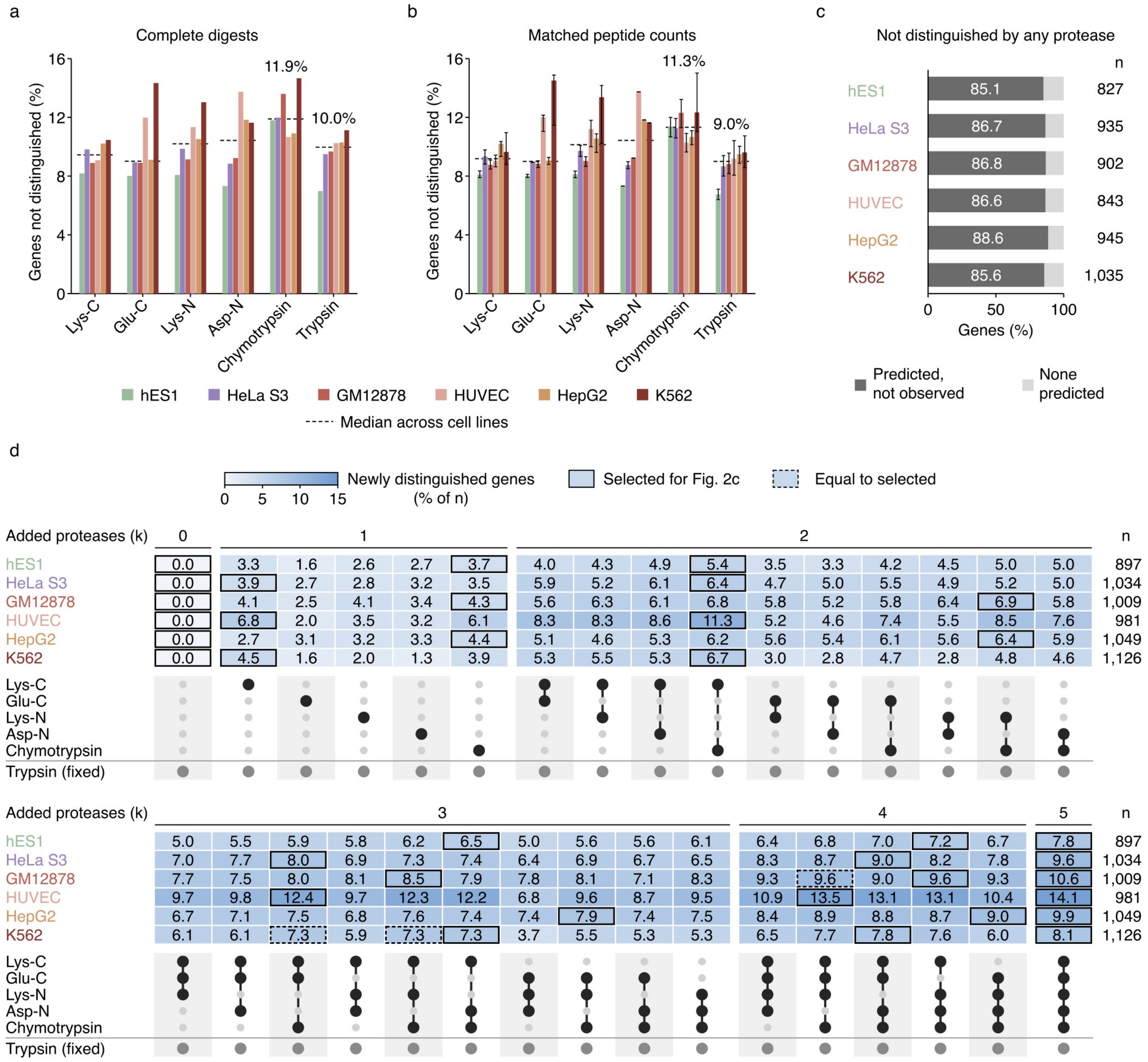



**Extended Data Fig. 4 | Gene-unique peptide evidence across single and combined digests.**

**a,** Percentage of represented genes without a gene-unique peptide in each complete digest across six human cell lines. Dashed lines show medians across cell lines for each protease. **b,** The same comparison after matching peptide counts within each cell line by 200 random subsamples to the smallest digest. Bars show subsample medians and whiskers the 2.5th-97.5th percentiles; dashed lines show medians across cell lines. Whiskers represent subsampling variation. **c,** Genes with no observed gene-unique peptide in any of the six digests ($k = 5$ in Fig. 2c), within the fixed trypsin-represented gene sets. Stacked bars classify genes as having a predicted but unobserved gene-unique peptide or no predicted gene-unique peptide; $n$ denotes the number of genes. Predictions assume complete cleavage, no missed cleavages, peptide lengths of 9-40 residues and isoleucine–leucine equivalence. The Results sheet in Supplementary Data gives the counts for the full Never distinguished class in Fig. 2c.

**d,** Recovery of gene-unique evidence across all 32 trypsin-inclusive combinations (columns, grouped by added proteases, $k$, in two blocks; rows, cell lines) at full depth. Heatmap values show the percentage of genes unresolved after trypsin alone that acquire a gene-unique peptide when the indicated proteases are added; $n$ gives the number unresolved after trypsin. Dots indicate the added proteases. Solid outlines mark the retrospectively selected combinations used in Fig. 2c; dashed outlines indicate ties.

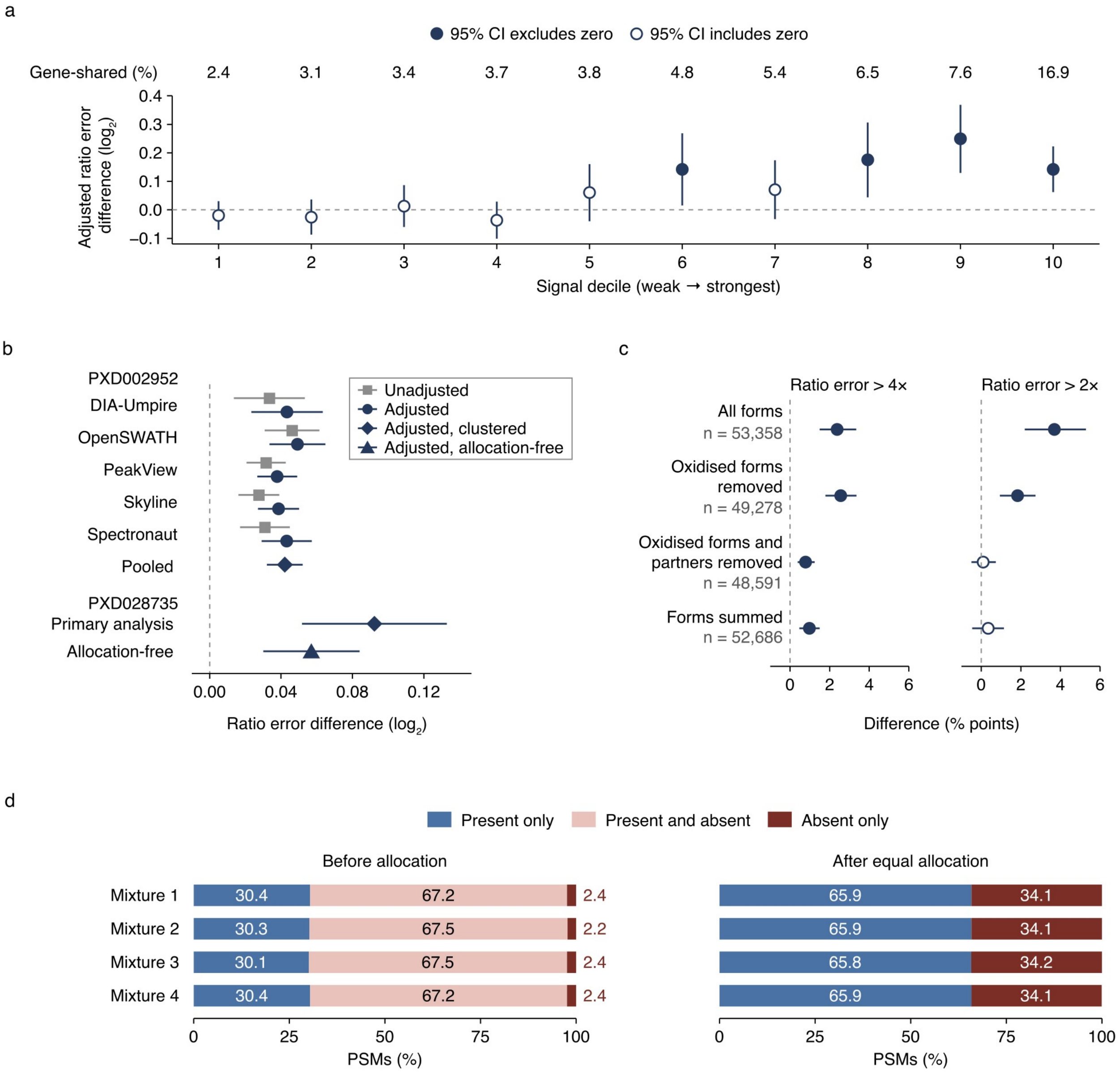


**Extended Data Fig. 5 | Gene-shared quantification error by signal, software and oxidation treatment, and counts assigned to absent organisms.**

**a,** Difference in mean absolute $log_2$ ratio error (gene-shared minus gene-unique) across signal deciles, adjusted for species within each decile (53,358 precursor-form measurements from PXD028735). Labels give the gene-shared percentage in each decile. **b,** The same contrast for five tools run on the same PXD002952 acquisitions, with unadjusted and adjusted estimates per tool and one pooled adjusted estimate. PXD028735 shows the primary adjusted and adjusted allocation-free estimates. **c,** Percentage-point differences in the frequency of >4× and >2× ratio errors (gene-shared minus gene-unique) under four methionine-oxidation treatments. The first three treatments use precursor forms. The fourth sums modification states by peptide sequence and charge using the peptide-charge population of Fig. 3c. The Checks sheet in Supplementary Data gives counts for each treatment. In a–c, filled markers indicate that the 95% confidence interval excludes zero; open markers indicate that it includes zero. In b, intervals use HC3 covariance for per-tool and allocation-free fits and peptide-clustered CR1 covariance for pooled and primary fits; in c, intervals are from a whole-peptide-cluster bootstrap. **d,** Counts of accepted peptide-spectrum matches (PSMs, PeptideProphet probability ≥0.99) in four replicates of the iPRG-2020 defined-organism mixture (PXD034795). Before allocation, counts are classified by compatibility with protein records from present organisms only, present and absent organisms, or absent organisms only. After equal allocation among compatible protein records, counts are classified by destination to present- or absent-organism records. Bars show percentages of accepted PSM counts, not signal intensity or distinct peptide counts.

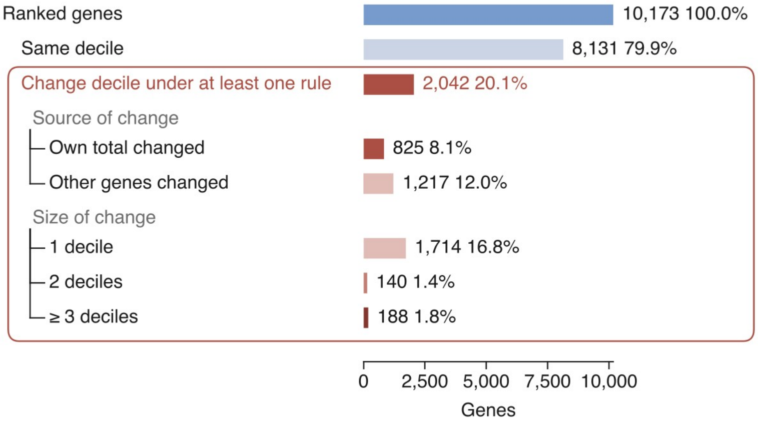


**Extended Data Fig. 6 | Allocation rules move genes in a ranking of allocated signal without adding identifying evidence.**
Peptide intensities from the ProteoBench defined-ratio mixture (PXD028735) were assigned under three rules. Unique-only uses gene-unique peptides, equal division splits shared signal equally among compatible genes, and evidence-weighted allocation splits shared signal in proportion to each gene’s unique peptide signal. Ranks were compared with unique-only for the 10,173 genes with defined totals under all three rules. Of these, 2,042 genes (20.1%) changed decile under at least one allocation rule. Among movers, the bars distinguish genes whose allocated total changed from those whose rank shifted as other genes changed. The magnitude is the largest absolute decile shift under either allocation rule. Percentages are of all 10,173 ranked genes.

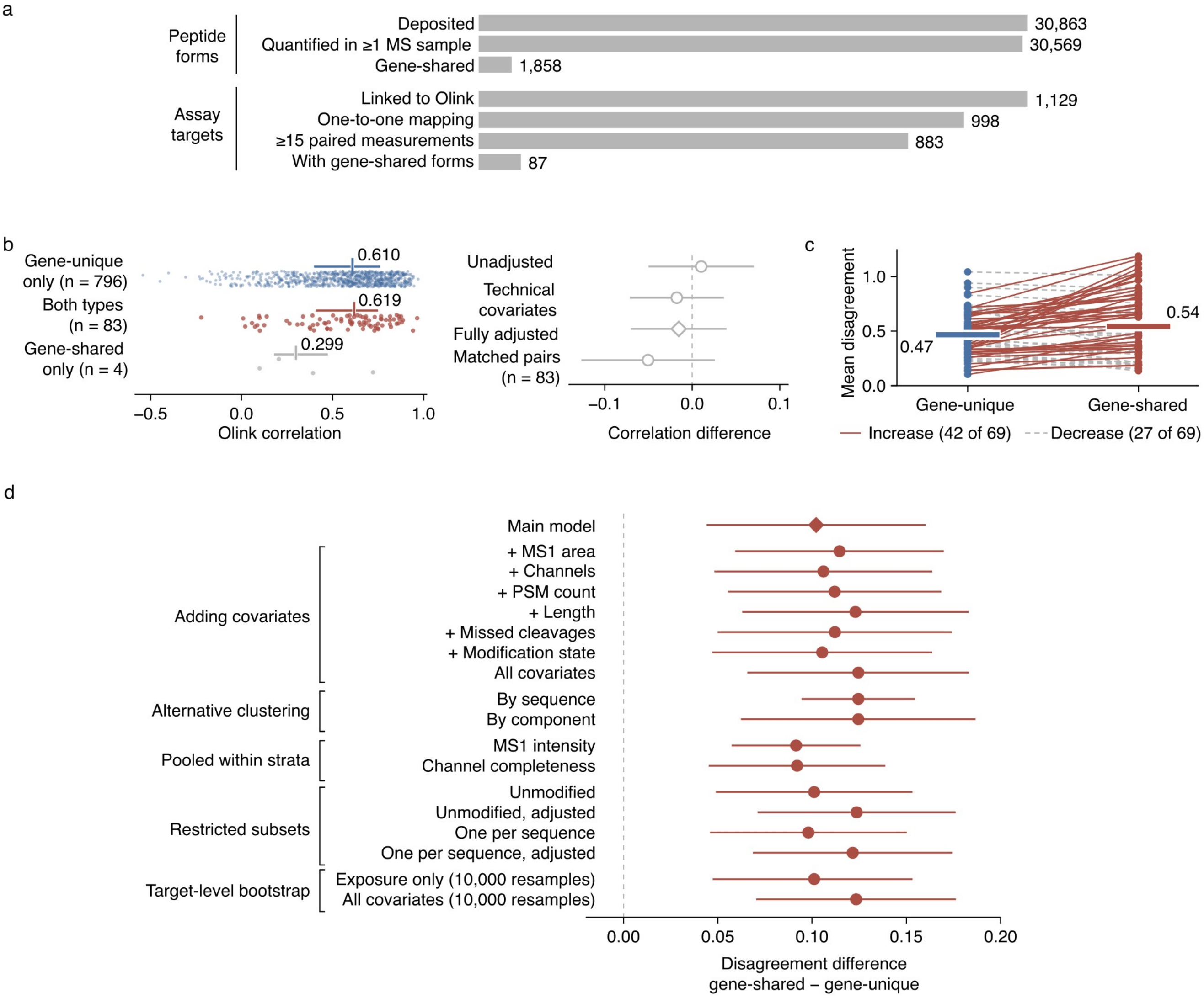


**Extended Data Fig. 7 | Gene-shared peptide forms agree less closely with an antibody-based assay within the same target.**

Peptide forms were classified as gene-unique or gene-shared and compared with Olink measurements of the same assay targets. **a,** Counts of peptide forms and assay targets. The 30,569 forms were quantified in at least one deposited MS sample before linkage to Olink. **b,** Left, target-level Spearman correlations for targets with gene-unique forms only ($n = 796$), both classes ($n = 83$) or gene-shared forms only ($n = 4$). Bars show interquartile ranges and ticks show medians. Right, difference in MS–Olink correlation between proteins measured using both gene-unique and gene-shared peptides and those measured using only one class. **c,** Disagreement ($1 - \text{Spearman } \rho$) for each peptide class within 69 targets (1,502 forms). Lines connect means within a target, with solid red for increases and dashed grey for decreases. Horizontal bars show medians across target means. **d,** Estimated difference in disagreement (gene-shared minus gene-unique) under the main model and 17 sensitivity specifications. In b (right) and d, lines show 95% confidence intervals and open markers indicate intervals including zero. The within-target analysis of revised peptide classes was post hoc. The registered primary analysis was inconclusive.

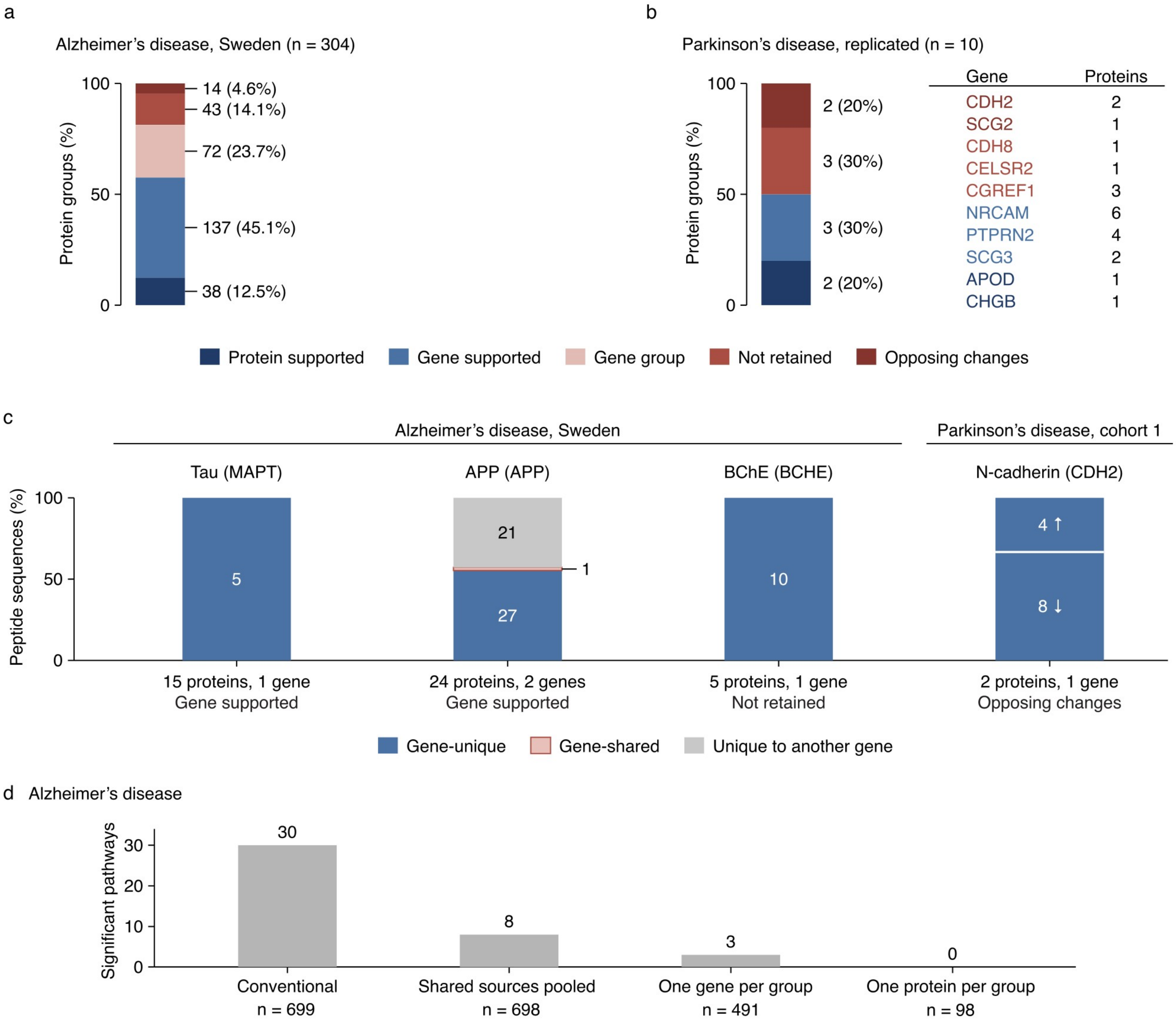


**Extended Data Fig. 8 | Molecular resolution of disease-associated peptide signals.**

**a,** Reassessment of 304 protein groups from the Swedish Alzheimer’s disease cohort selected at a false-discovery rate (FDR) of 5% or less and an increase or decrease of at least 1.2-fold. The 14 groups with opposing changes passed both thresholds and fewer than 70% of tested component peptides with nonzero effects shared the majority direction. **b,** Reassessment of ten Parkinson’s disease protein groups with FDR $\leq 5\%$ in one cohort, nominal $P \leq 0.05$ in the other and concordant direction. Seven of the ten components were screened for opposing changes using standardised peptide effects. The table beside the bars gives the number of compatible reference proteins for each reported gene. In a and b, bars show percentages and labels give group counts. Protein support requires a retained association, a resolved gene identity and one compatible reference protein. Gene support leaves the protein form unresolved. “Not retained” means the reassessed association no longer met the criteria of its panel. **c,** Peptide composition of the complete compatible groups for tau (*MAPT*), APP and BChE in Sweden and N-cadherin (*CDH2*) in Parkinson’s disease cohort 1. Figure 4d shows the tau association from Berlin. Bars show sequence percentages and labels give counts for peptides unique to the named gene, shared across genes or unique to another gene in the group. Arrows indicate the direction of *CDH2* peptide changes. **d,** FDR-significant Reactome pathways in Alzheimer’s disease under four representations. Values of $n$ give the numbers of eligible pathways tested under each representation.

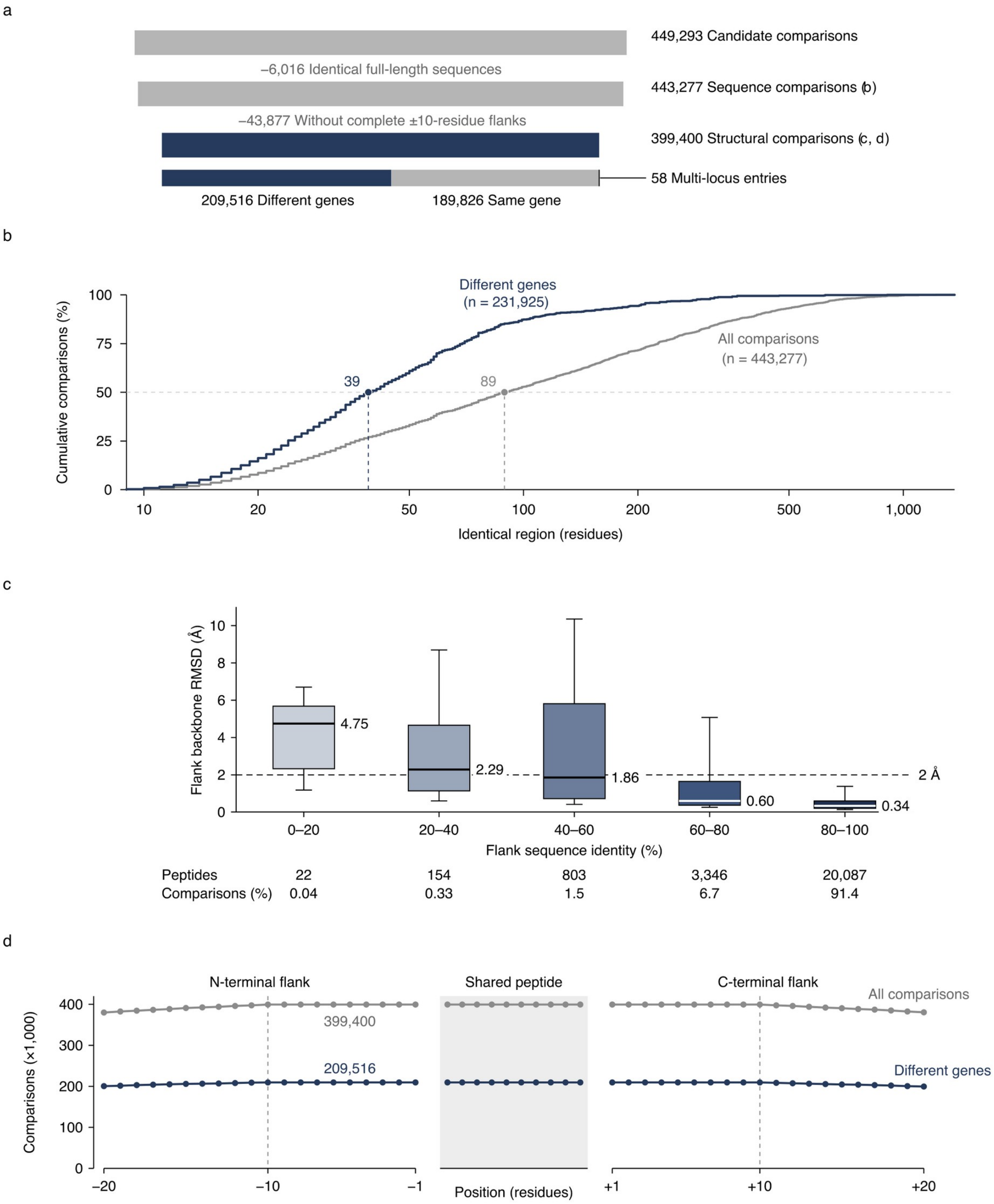


**Extended Data Fig. 9 | Identical-sequence extent and local structural resemblance around shared peptides.**

**a,** Filtering of shared-peptide–protein-pair comparisons from the 36-search subset. Excluding identical full-length sequences left 443,277 comparisons for sequence analysis. Structural comparisons required complete ten-residue flanks on both sides and sufficient mean prediction confidence over the peptide and flanks, leaving 399,400 comparisons. Each shared peptide contributes a separate comparison for a given protein pair. **b,** Cumulative distributions of the longest uninterrupted identical region containing the shared peptide. Median length was 89 residues overall and 39 residues in the subset of pairs encoded by different genes. The horizontal guide marks 50% and the length axis is logarithmic. **c,** Flank backbone root-mean-square deviation (RMSD) after alignment on the shared peptide, grouped by flank sequence identity. Each peptide contributes the median of its pairwise RMSDs within each stratum. Boxes show interquartile ranges, lines mark medians and whiskers span the 10th–90th percentiles. The dashed line marks 2 Å. Counts below the boxes are peptides and percentages are of pairwise comparisons. **d,** Counts of all comparisons (grey) and different-gene comparisons (blue) at each position in Fig. 5b. Counts decline beyond ten residues where some models lack a corresponding residue. Peptide mapping treats isoleucine and leucine as equivalent. Structural comparisons require identical peptide sequences.

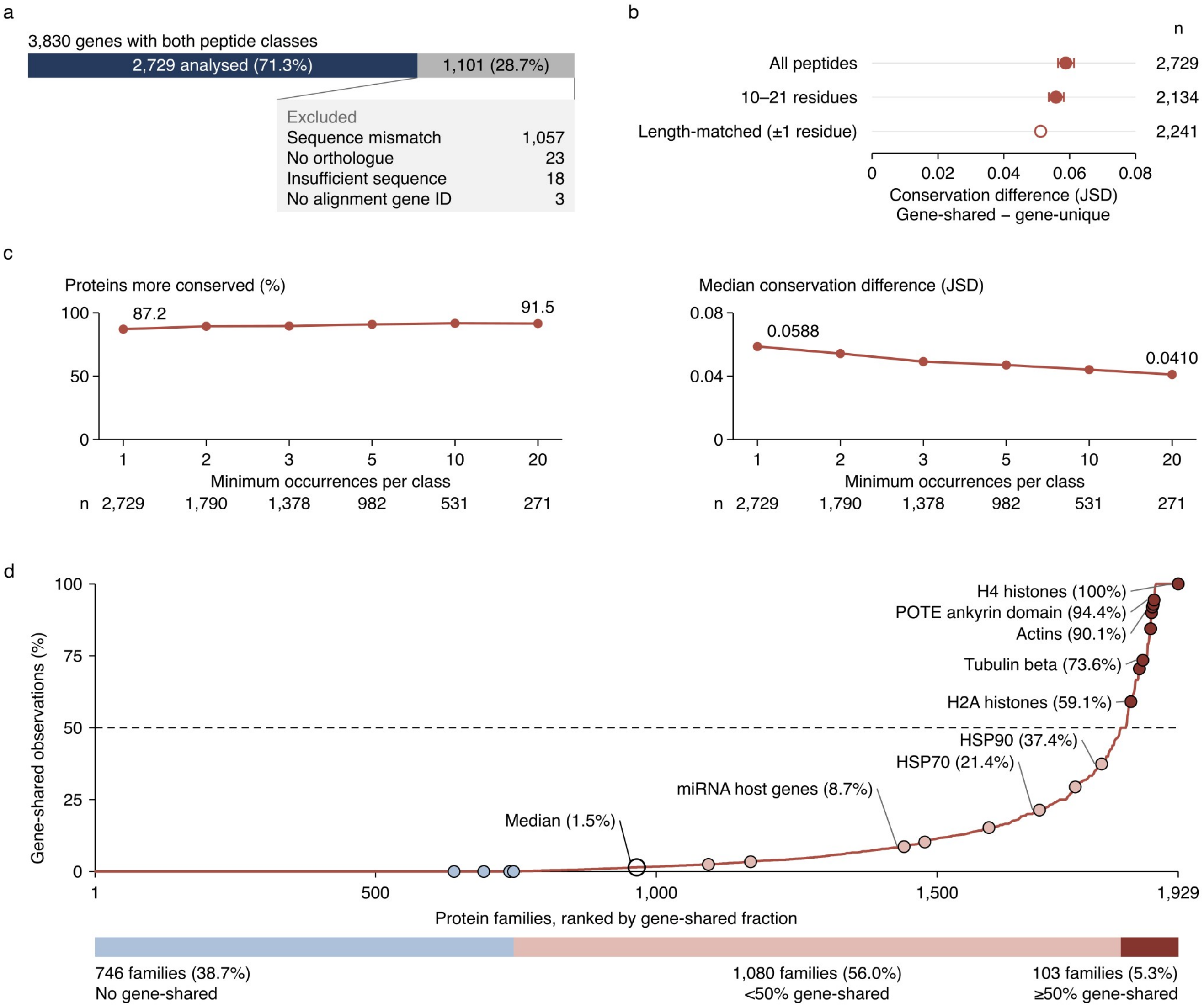


**Extended Data Fig. 10 | Evolutionary conservation of shared peptide regions within proteins, and variation in peptide sharing across protein families.**
Conservation is the base-2 Jensen–Shannon divergence (JSD) between the weighted vertebrate orthologue residue distribution and a fixed amino-acid background. Higher scores indicate greater conservation. **a,** Selection of genes with evaluable regions of both peptide classes in their representative protein. **b,** Median within-protein conservation difference (gene-shared minus gene-unique) for all evaluable regions, regions of 10–21 residues and regions matched within one residue. Bars show exact distribution-free 95% confidence intervals. The open marker denotes the descriptive post hoc comparison matched to within one residue, for which no confidence interval was calculated. **c,** Sensitivity to the minimum number of evaluable occurrences of each class per protein. Plots show the percentage of proteins with higher conservation in gene-shared regions and the median within-protein difference. Values of $n$ give the numbers of eligible proteins. **d,** The 1,929 HGNC-curated families ranked by the fraction of gene-shared observations. One observation is one distinct search–peptide–family combination. Coloured markers identify the 21 families in Fig. 5d. The lower bar groups families with no gene-shared observations, a nonzero fraction below 50% or a fraction of at least 50%.
