## Supplementary Methods for "Peptide sharing limits protein attribution across human proteomics"

*Correspondence to William A. Donald (w.donald@unsw.edu.au)

*Citation numbers refer to the reference list in the main manuscript.*

### Supplementary Methods

#### Dataset selection and peptide identification

Each PeptideAtlas database search covered one sample record and could include several runs, fractions or specimens. Only the 70 PeptideAtlas searches had comparable run and spectrum totals. We split search 18881 (PXD008003) by cell line using direct MS/MS evidence.

We accepted the PeptideAtlas identifications without reapplying the build thresholds. For the four MCF7 and HeLa trypsin experiments (PXD004452) and the three PXD008003 cell lines, we excluded reverse hits, potential contaminants and identifications transferred between runs without direct MS/MS evidence. For PXD004452, the published 1% false-discovery rate applied to the combined search.[48] We imposed no additional experiment-specific error threshold. Within each plasma TMT set, we required at least one peptide-spectrum match and $q \leq 0.01$. We applied each cerebrospinal fluid study’s 1% false-discovery rate filter. For prefrontal cortex, peptides required a positive MS/MS spectral count in at least one donor. The Studies sheet in Supplementary Data lists the filters by dataset.

We ranked eligible combinations of protease category, instrument family and search-depth tertile from least to most frequent. For the 36-search subset, we selected one database search from each of the first 36 combinations. We required at least 50 searched spectra per search and allowed at most two searches per project and three per biological context. Here we kept the three PXD008003 cell lines together.

#### Peptide attribution and connected gene groups

We assessed uniqueness relative to the reference sequences examined (Methods, Reference proteome mapping). For the 77 matched reference proteins encoded at multiple loci, we retained every verified locus. Of the 38 matched entries that contributed no represented HGNC gene, 31 lacked a resolved identity, six mapped to non-HGNC loci and one had conflicting assignments. We counted *IGHD*, *IGHE*, *IGHM*, *IGKC* and *SYNGR2* among genes without shared peptides. We could not assess whether these genes were distinguished in datasets where every matching peptide had unresolved gene identity.

In Extended Data Fig. 1a, a reference-protein group and a gene group corresponded exactly if they contained the same reference proteins in the same analysed dataset. We counted other groups separately at each level. We chose complete networks to illustrate different patterns of sharing. In the H1 Lys-N example (Extended Data Fig. 2a), the peptide that distinguished H1-1 under exact matching also matched other H1 entries when we treated isoleucine and leucine as equivalent. The Lys-N and chymotrypsin datasets also differed in acquisition depth.

#### Sensitivity to dataset selection and reference coverage

We recalculated sharing after omitting each study in turn. Separately, we tested the effect of excluding the four PXD004452 trypsin experiments, excluding all 36 PXD024364 digests or combining the three SUMO cell lines. To give each study equal weight, we took the median of the 32 study medians. The highest percentage in Fig. 1e came from a dataset with ten represented genes. Supplementary Data gives the counts by dataset (Studies) and selected sensitivity analyses (Checks).

For Extended Data Fig. 3b, we counted each represented gene once under each reference. Within each database search, we examined the additional matches of each peptide that was gene-unique in the reviewed reference. We distinguished matches to other established loci from matches to entries with conflicting assignments, entries without locus information and noncanonical open reading frames.

#### Peptide filtering and protease comparisons

Of the 1,535,232 mapped sequences, 224 matched only entries without an established locus. The remaining 1,535,008 entered the filtering analysis (Fig. 2a), including 788 that matched one established locus and at least one entry of unresolved identity. For each gene, we counted all distinct compatible sequences regardless of sharing class. The 469,000 gene instances included only HGNC genes. We retained the 96 occurrences of non-HGNC loci as possible sources when assessing ambiguity.

Of 42,868 group occurrences, 26,207 had at least one member without gene-unique evidence before filtering. We classified the outcome for each of these 26,207 occurrences at every threshold (Methods, Peptide-count and length filtering). A single remaining gene could still lack a distinguishing peptide. We also assessed the effect of removing all gene-shared sequences. Supplementary Data (Checks) gives selected thresholds and the deletion control.

The six-protease series used matched 1-mg aliquots of one lysate per cell line.[7] All 36 digests contributed to the prevalence collection. The HeLa S3 Lys-N and HUVEC Asp-N digests (searches 18583 and 18597) also contributed to the 36-search subset. Fig. 2b,c uses the full peptide lists.

The smallest digest remained intact in all 200 draws (Glu-C in HeLa S3 and Asp-N elsewhere). For Extended Data Fig. 4b, we calculated the percentage of represented genes lacking gene-unique evidence for each digest and subtracted the trypsin percentage within each cell line and draw. The exact paired analysis used the six cell-line medians of these differences, with Holm adjustment for five comparisons. With one digest per enzyme and cell line, the intervals reflect subsampling alone.

For the withheld-trypsin control, we required enough unused peptides from the same digest to match the first subsample. In each draw, we compared recovery from those peptides with recovery from an equal number from each alternative digest. The denominator varied with the first trypsin subsample (Methods, Peptide subsampling). Supplementary Data (Checks) reports median recovery over 200 draws by cell line and added protease.

A gene classified as “Never distinguished” in Fig. 2c could have a gene-unique peptide in a digest where it had no shared peptides. The Results sheet in Supplementary Data distinguishes these genes from those lacking gene-unique evidence across all six digests. Extended Data Fig. 4c includes only genes without an observed gene-unique peptide in any of the six digests. In the theoretical digests, trypsin cleaved after K or R, Lys-C after K, Glu-C after E and chymotrypsin after F, W, Y or L, except before proline. Lys-N and Asp-N cleaved before K and D, respectively.

#### Peptide intensities, ratio errors and signal allocation

For ProteoBench (Fig. 3b–d), we summed methionine-oxidation states within each acquisition before log transformation. In Fig. 3b, we calculated the difference between median $\log_2$ intensities in each acquisition across all three species. For Fig. 3b,c, peptides matching a reference protein encoded by several genes were gene-shared. For Fig. 3d, we counted those genes together (Methods, Shared-signal allocation analysis).

For Extended Data Fig. 5a, we divided precursor forms into deciles of mean $\log_2$ intensity and estimated the difference in absolute $\log_2$ ratio error between gene-shared and gene-unique forms within each decile. We adjusted for species and used CR1 standard errors clustered by stripped peptide sequence. For Extended Data Fig. 5b, unadjusted LFQbench models included sharing class alone. Adjusted models added mean $\log_2$ intensity and species. We used HC3 covariance for individual pipelines and the allocation-free ProteoBench analysis. In the latter, we summed normalised quantities by stripped sequence within each acquisition before calculating means on the $\log_2$ scale and required at least two positive acquisitions per condition. Both benchmarks excluded peptides compatible with multiple species.

We compared four treatments of methionine oxidation (Extended Data Fig. 5c). We kept all precursor forms separate, excluded oxidised forms, excluded both oxidised forms and their unmodified counterparts, or summed modification states as in Fig. 3c. For paired exclusions, an oxidised form anywhere in the full set of confident identifications excluded the corresponding unmodified sequence–charge pair. At each threshold (absolute $\log_2$ ratio error >1 or >2), we subtracted the percentage of gene-unique measurements exceeding the threshold from the percentage of gene-shared measurements exceeding it. The 95% intervals span the 2.5th and 97.5th percentiles of 2,000 bootstrap samples drawn by resampling whole peptide sequences with all their measurements. Supplementary Data (Checks) gives the excess error rates by treatment.

For iPRG-2020 (Fig. 3e,f), we constructed the present-only database by removing *Salmonella bongori*, *Citrobacter freundii* and *Clostridium butyricum* records and retaining bacteriophage T4. We compared peptides that matched at least one record in both databases. We classified matches as confined to present organisms, shared between present and absent organisms, or confined to absent organisms. The original search settings could not be recovered, so we allowed matches at any position. Both reporting rules used the same remapped peptides and allocated counts. A name assigned to an absent organism was necessarily incorrect. Presence of the organism alone could not establish the identity of a particular protein. The deposit reported no decoy matches. The absent-organism rates are upper bounds because they can include peptide identification errors.

In Fig. 3b, the three SUMO cell lines are shown separately. We excluded quality controls from the UKOPS and UKCTOCS serum files and treated their four common runs as pooled references. The two HeLa S3 points represent different fragmentation methods (ETD and HCD, 35 runs each) applied to one Lys-N digest. The MCF7 and HeLa groups each included two trypsin experiments (PXD004452) of unspecified replicate type. HeLa also included a chymotrypsin digest (PeptideAtlas search 11980). Each plasma TMT set comprised 15 participant channels and one pooled standard. We classified peptides from cortex, plasma and defined mixtures against their respective search databases. For cortex and plasma, we linked accessions to genes through UniProt. The serum example in Fig. 3a retains the original peptide classes.

#### Comparison with an antibody-based protein assay

The deposited plasma MS data contained 30,569 quantified peptide forms before matching to the 88 participants with Olink measurements. We reclassified the forms using fully tryptic positions in human Swiss-Prot 2022_02, including isoforms, with a maximum length of 50 residues and cleavage allowed before proline. We kept the original assay assignments. We did not add the 36 newly compatible forms to the 30 targets they also matched. The complete sequence compatibility analysis allowed all positions in the same reference.

The prespecified primary analysis related disagreement ($1 - \text{Spearman } \rho$) to the fraction of quantified peptide forms shared between genes, adjusting for technical covariates. After reclassification, the estimated coefficient was 0.0904 (95% confidence interval −0.0593 to 0.2400). We also compared MS–Olink correlations for proteins measured with both peptide classes against those measured with only one (difference −0.0155, 95% confidence interval −0.0702 to 0.0392). Both comparisons were inconclusive.

For the prespecified within-target comparison, we replaced the planned random intercept with target fixed effects and used target-clustered CR2 standard errors (Methods, Peptide and antibody-assay comparison). We required variation in both measurements and at least 15 complete pairs per correlation. We included only targets with eligible forms in both peptide classes. The post hoc refit used the same correlations and revised peptide classes (1,502 form–assay pairs across 69 targets). When we allowed all compatible positions, the estimated difference in disagreement across 3,554 forms and 107 targets was 0.0570 (95% confidence interval 0.0084 to 0.1056, adjusted $P = 0.1353$). Supplementary Data (Checks) summarises the plasma comparison.

#### Disease proteomics reanalysis

In Fig. 4a, a protein group could contribute several claims if it named several genes. The 784 Alzheimer’s disease claims arose from 757 group–cohort combinations (640 distinct protein groups), and the 245 Parkinson’s disease claims from 242 combinations (208 distinct groups). Extended Data Fig. 8a counts the 304 selected Swedish protein groups once each, irrespective of the number of genes named.

For Alzheimer’s disease, we verified the 93,786-entry human search reference against sequences embedded in the deposited Spectronaut sessions. We linked isoforms by entry membership. We left 37 entries without a 2018 gene assignment and three with conflicting assignments unresolved. Checking the study-specific reference sequences and search eligibility left peptide assignments unchanged in both diseases.

In the broad reassessment (Fig. 4), we assessed direction using gene-unique peptides for the reported gene (Methods, Attribution of disease associations). For Extended Data Fig. 8a, we first tested each complete component in the Swedish cohort at a 5% false-discovery rate and then required a change of at least 1.2-fold. Only components meeting both thresholds were assessed for opposing changes. We flagged a reversal of the original effect or agreement below 70% among all tested peptides in the component with finite, non-zero effects. Agreement was the proportion in the majority direction.

In Parkinson’s disease (Extended Data Fig. 8b), we reapplied the cross-cohort replication criteria before assessing direction. Peptide detection, mapping and signal distribution determined eligibility without reference to diagnosis. The seven components screened in both cohorts each had at least two protein-unique peptides. The other three had at most one. Within each cohort, we divided each peptide’s $\log_2$ diagnosis coefficient by its residual standard deviation. Effects $\geq +0.1$ were positive and effects $\leq -0.1$ were negative. We flagged a component if either cohort had at least four estimable effects, at least two in each direction and fewer than 80% of directional effects in the majority direction. Neutral effects counted towards the minimum of four only.

The quantified backgrounds comprised 1,560 genes and 1,350 complete components in Alzheimer’s disease and 1,045 genes and 783 complete components in Parkinson’s disease. For the restricted Alzheimer’s disease analyses, we limited the background to the corresponding eligible components.

To test sensitivity to pathway membership in Alzheimer’s disease, we selected the 30 pathways with the lowest nominal $P$ values in each representation and added all pathways significant after Benjamini–Hochberg adjustment. In each of 10,000 draws, we sampled membership independently for each component and pathway. The probability of membership was the fraction of compatible genes belonging to that pathway. We kept the component background fixed, repeated the enrichment test and assigned $P = 1$ to pathways outside the range of 5–500 members. We applied the Benjamini–Hochberg adjustment across the candidate pathways within each draw. We reported the percentage of draws with nominal or adjusted $P \leq 0.05$ and the median and 2.5th and 97.5th percentiles of the overlap fraction.

#### Protein structure and sequence conservation

For Fig. 5b, each shared peptide contributed every pair of retained models, so a protein pair could recur for different peptides. We defined the different-gene subset post hoc. The primary analysis included verified models for reviewed and unreviewed entries. In the sensitivity analysis, we restricted the models to reviewed entries before applying the ten-model limit per peptide. For Extended Data Fig. 9b, we measured the identical region for every eligible protein pair sharing a peptide before applying the flank coverage and confidence criteria.

We restricted vertebrate orthologues to descendants of NCBI taxon 7742. We calculated the effective sample size as $(\Sigma w)^2/\Sigma w^2$, where $w$ denotes each species’ weight in that alignment column. Larger divergence from the background amino-acid frequencies indicated greater conservation.

Alongside the length sensitivity analysis (Methods, Sequence-conservation analysis), we made two descriptive post hoc comparisons. We matched lengths to within one residue and varied the minimum number of occurrences per class (Extended Data Fig. 10b,c).
